# A Distributed Whole-Brain Signature Tracks Individual Differences in Emotion Regulation Success Across the Laboratory, Daily Life, and Adulthood

**DOI:** 10.64898/2026.12.03.771201

**Authors:** Ruien Wang, Natalia Castro Gonzalez, Leonie Koban, Carmen Morawetz, Anita Tusche

## Abstract

Emotion regulation difficulties are a transdiagnostic hallmark of mood, anxiety, and substance-use disorders, making the identification of brain-based markers of individual differences in emotion regulation a central goal of clinical neuroscience. However, recent work suggests that common behavioral and neural indicators of emotion regulation neither converge nor relate to canonical regulatory brain circuits, questioning whether neuroimaging can capture individual differences in regulatory capacity. Variance in this capacity may be encoded not in the magnitude of regional responses, which is influenced by overall brain responsivity, but in the configuration of distributed brain activity. Here, we tested this possibility across three independent datasets (*N* = 755; 11 studies from five countries; ages 18–88 years). We quantified whole-brain emotion regulation signature expression during reappraisal (Regulate) relative to emotion generation (Look), based on magnitude-normalized activation patterns. Relative pattern expression scores (rPES) tracked individual differences in task-based regulation success across all three datasets and predicted success in held-out studies. Models trained exclusively on laboratory data also predicted lower negative affect (anxiety, stress, and loneliness) in daily life, assessed through one-week experience sampling. Although the signature’s ability to discriminate regulation from emotion generation weakened beyond young adulthood, rPES remained behaviorally informative and statistically mediated age-related declines in regulation success. Together, these findings suggest that distributed whole-brain pattern configuration reflect individual differences in emotion regulation across laboratory and real-world contexts and the adult lifespan. They highlight the potential of distributed brain signatures as candidate brain-based markers and identify age as an important boundary condition.

## INTRODUCTION

Difficulties in emotion regulation (ER)—the ability to influence one’s emotional experiences and responses—are implicated across mood, anxiety, and substance-use disorders and associated with adverse social, occupational, and physical-health outcomes [1, 2]. Understanding individual differences in ER is therefore central to identifying mechanisms of vulnerability and resilience, with implications for prevention, intervention, and treatment outcomes. Cognitive reappraisal, which involves changing how one interprets an emotionally evocative situation to alter its emotional impact, is one of the most extensively studied ER strategies and a core component of cognitive-behavioral therapy [3]. It thus provides an important model for investigating the neural processes underlying ER and their relevance to mental health. Decades of neuroimaging research have mapped reappraisal onto coordinated activity in distributed prefrontal, cingulate, parietal, insular, and subcortical systems [4–8]. However, the neural mechanisms that explain why individuals differ in their momentary success at using this strategy remain poorly understood. This gap was recently highlighted by the NIDER consortium, whose large-scale investigation across 40 fMRI datasets (N = 2,175) found that conventional neural measures, such as the strength of prefrontal engagement and amygdala down-regulation, were not reliably associated with individual differences in regulatory capacity as captured in trait questionnaires or task-evoked momentary affective states [9]. These findings challenge the assumption that individual differences in ER can be understood simply by examining activity in canonical regulatory brain regions or systems.

One promising direction is to consider how brain activity is coordinated across distributed systems. Successful reappraisal involves multiple interacting processes, including representing an emotional response, constructing an alternative interpretation, and implementing that interpretation to change the response. Consistent with this view, Bo and colleagues [10] identified distinct components of reappraisal-related brain activity spanning distributed systems involved in cognitive control, appraisal, and emotional responding, with activity across prefrontal and emotion-generating regions jointly predicting reappraisal success. Other studies have linked task-modulated coupling between the amygdala and prefrontal cortex to individual differences in regulation success [11, 12], and large-scale cortical reconfigurations during reappraisal to both regulation success and negative affect in daily life [13]. Together, these findings suggest that individual differences in regulation success may be better understood by considering the coordinated configuration of neural responses across the brain, and in how distinctly this configuration differentiates regulation from emotion generation within a person, than by focusing on individual regions or predefined systems.

One approach to capturing such distributed patterns is through whole-brain signatures, which characterize spatial patterns of activity across the brain that collectively distinguish psychological processes. Such multivariate approaches have been used to characterize complex psychological and physiological processes, including physical pain [14], negative affect [15], reward [16], craving [17], as well as discrete emotional states [18] and characterize neural processes associated with emotion regulation [19–22]. Building on this work, Jiang and colleagues [23] recently developed a whole-brain signature that distinguishes cognitive reappraisal from emotional responding. The signature can be used to quantify the extent to which an individual’s brain-activation pattern resembles the distributed pattern associated with emotion regulation. When expression of such a whole-brain map is calculated from activation maps normalized for overall response magnitude, it reflects the relative spatial configuration of activity rather than its absolute strength [17, 24], potentially reducing susceptibility to the whole-brain responsivity confound identified by the NIDER consortium [9]. Whole-brain signatures may therefore provide a promising approach to investigating whether distributed activity patterns capture individual differences in regulatory success that are missed by conventional regional or system-level measures. Importantly, this multivariate approach also provides a way to revisit the question raised by the NIDER consortium: whether neural measures can capture individual differences in ER once differences in overall brain responsivity are taken into account.

But demonstrating that these activation patterns capture meaningful variation in ER is only a first step toward establishing their broader relevance. Their validity also depends on whether they generalize beyond the laboratory, relate to variance in emotional functioning in everyday life, remain informative across adulthood, and extend across different demographic and cultural contexts. The first addresses the ecological relevance of the signature: does it capture individual differences that manifest not only in momentary regulation success under controlled conditions but also in everyday emotional experiences? Such evidence would suggest that the signature reflects broader variation in emotional functioning, with potential relevance to mental health, rather than task-specific performance alone. Beyond ecological relevance, examining generalizability across age groups and cultural contexts is essential for establishing whether the signature captures meaningful individual differences in ER across diverse populations, rather than reflecting characteristics of the specific samples in which it was developed.

The generalizability of this signature across the adult lifespan is particularly important, given that emotion regulation and its neural implementation change across adulthood, although the direction and magnitude of these changes depend on the strategy used, the regulatory context, and the stage of life [25–27]. This raises the possibility that a brain signature developed primarily in young adults may not capture individual differences equally well at other stages of adulthood. For instance, the neural implementation of reappraisal continues to mature into young adulthood [28–30], and the neurobiological bases of emotion regulation have been described as following a lifespan trajectory spanning development and aging [5]. Older adults may increasingly rely on situation selection and attentional deployment [27, 31, 32], contributing to more positive emotional experiences [33, 34], as proposed by socioemotional selectivity theory [35, 36]. At the same time, age-related changes in cognitive control may make cognitively demanding strategies such as reappraisal more difficult [32, 37, 38], and behavioral studies have reported reduced reappraisal success in older relative to younger adults [39–41]. Previous work using our third dataset, the CamCAN sample [42], which spans a broad age range including late adulthood, similarly identified age-related differences in behavioral regulation success [43]. These behavioral changes occur alongside widespread age-related differences in brain structure, functional connectivity, and large-scale network organization [38, 44, 45], which could alter the expression of a multivariate signature developed primarily in young adults. Thus, a signature developed in young adults may capture emotion regulation at only one point along this trajectory.

Here, we tested the whole-brain ER signature recently developed by Jiang and colleagues [23] across three independent datasets (N = 755, comprising 11 studies; ages 18–88 years). First, we confirmed whether the signature distinguished emotion regulation (reappraisal) from emotional responding (look) across datasets differing in task versions, samples, and scanners. Second, we examined whether relative pattern expression (rPES)—the difference in signature expression between regulation and emotional responding, calculated from magnitude-normalized activation maps to minimize the influence of individual differences in overall brain responsivity [17, 24]—captured individual differences in task-based regulation success and emotional experiences in daily life. We expected greater rPES to be associated with better regulation success and more favorable emotional experiences. We further tested whether these brain–behavior relationships generalized to held-out participants using out-of-sample predictions [46, 47]. Finally, we examined age-related variation in signature expression and its behavioral relevance, including whether rPES statistically accounted for age-related differences in task-based regulation success in our third dataset, which covered a broad age range [42].

## RESULTS

Across analyses, we leveraged the complementary characteristics of three previously published datasets [10, 13, 42] (discovery sample, DS, *n* = 358; replication sample 1, RS1, *n* = 282; and replication sample 2, RS2, *n* = 115; Table 1) to assess distinct aspects of signature validity, behavioral relevance (individual differences in regulation success), and generalizability (to real-world emotional experiences and across adulthood). For condition-level validation of the ER signature, we used RS1 and RS2 as independent datasets, excluding DS because it had been used in the original signature validation. To maximize sample size and heterogeneity, analyses of individual differences in regulation success included all three datasets (*N* = 755). Analyses of real-world emotional experiences were restricted to RS1 Study 10, the only sample with real-world experience-sampling measures. Finally, age-related analyses focused on RS2, the only sample with sufficient representation across young, middle, and later adulthood (Figure S1).

**Table 1.** Demographic and task information per dataset and study.

| Study | Reference | N (female) | Mean Age (SD) [Range] | Study Location | Regulation Duration | Total Trial Number |
|---|---|---|---|---|---|---|
| *Discovery Sample (DS)* | [10] | 358 (176) | 42.04 (6.96) [30, 55] |  |  |  |
| 1 | [48, 49] | 182 (87) | 43.45 (7.24) [30, 55] | USA | 7 sec | 45 |
| 2 | [48, 49] | 176 (89) | 40.58 (6.31) [30, 51] | USA | 7 sec | 45 |
| *Replication Sample 1 (RS1)* | [13] | 282 (171) | 24.95 (7.47) [18, 60] |  |  |  |
| 3 | [50] | 24 (21) | 22.8 (3.30) [19, 35] | Austria | 8 sec | 240 |
| 4 | [51] | 37 (31) | 22 (2.58) [18, 32] | Germany | 8 sec | 144 |
| 5 | [52] | 34 (29) | 23.17 (3.44) [18, 31] | Germany | 4 sec | 140 |
| 6 | [53] | 29 (13) | 24.52 (4.25) [19, 35] | Germany | 4 sec | 96 |
| 7 | [12] | 23 (12) | 25.70 (5.95) [20, 47] | Germany | 8 sec | 168 |
| 8 | [54] | 23 (15) | 22.96 (3.57) [19, 35] | Germany | 8 sec | 168 |
| 9 | [55] | 57 (20) | 32.47 (11.25) [18, 60] | Germany | 8 sec | 90 |
| 10 | [13] | 55 (30) | 21.38 (5.10) [18, 40] | Canada | 6 sec | 80 |
| *Replication sample 2 (RS2)\** |  |  |  |  |  |  |
| 11 | [42] | 115 (48) | 55.98 (17.90) [25, 88] | United Kingdom | 30 sec | 40 |

*Note:* SD = Standard Deviation. \* Cambridge Centre for Ageing and Neuroscience sample (CamCAN)

### Behavioral Variation in Emotion Regulation Success

#### Laboratory Regulation Success

Participants in all three datasets completed a version of a well-established ER task during fMRI scanning (Figure 1A) [12, 55–58]. Figure 1B displays the distributions of standardized emotion regulation success scores in each individual sample (DS: 0.01 ± 0.98; RS1: −0.01 ± 0.99; RS2: 0.01 ± 1.00; Mean ± SD, z-scored) and the full sample (0.003 ± 0.98), with higher scores indicating more regulatory success. Scores were computed as the participant-specific difference between mean affective state ratings in the “Regulate” and “Look” conditions (Regulate − Look). Importantly, although scores are centered around zero in Figure 1B due to standardization, the underlying non-standardized scores were predominantly positive across studies, indicating more positive affect states after regulation (Figure S2, Table S2). Task-based emotion regulation success varied widely across individuals in all three samples, providing an opportunity to test whether variance in the expression of the whole-brain signature of emotion regulation captured meaningful individual differences in regulatory ability.

**Figure 1.**
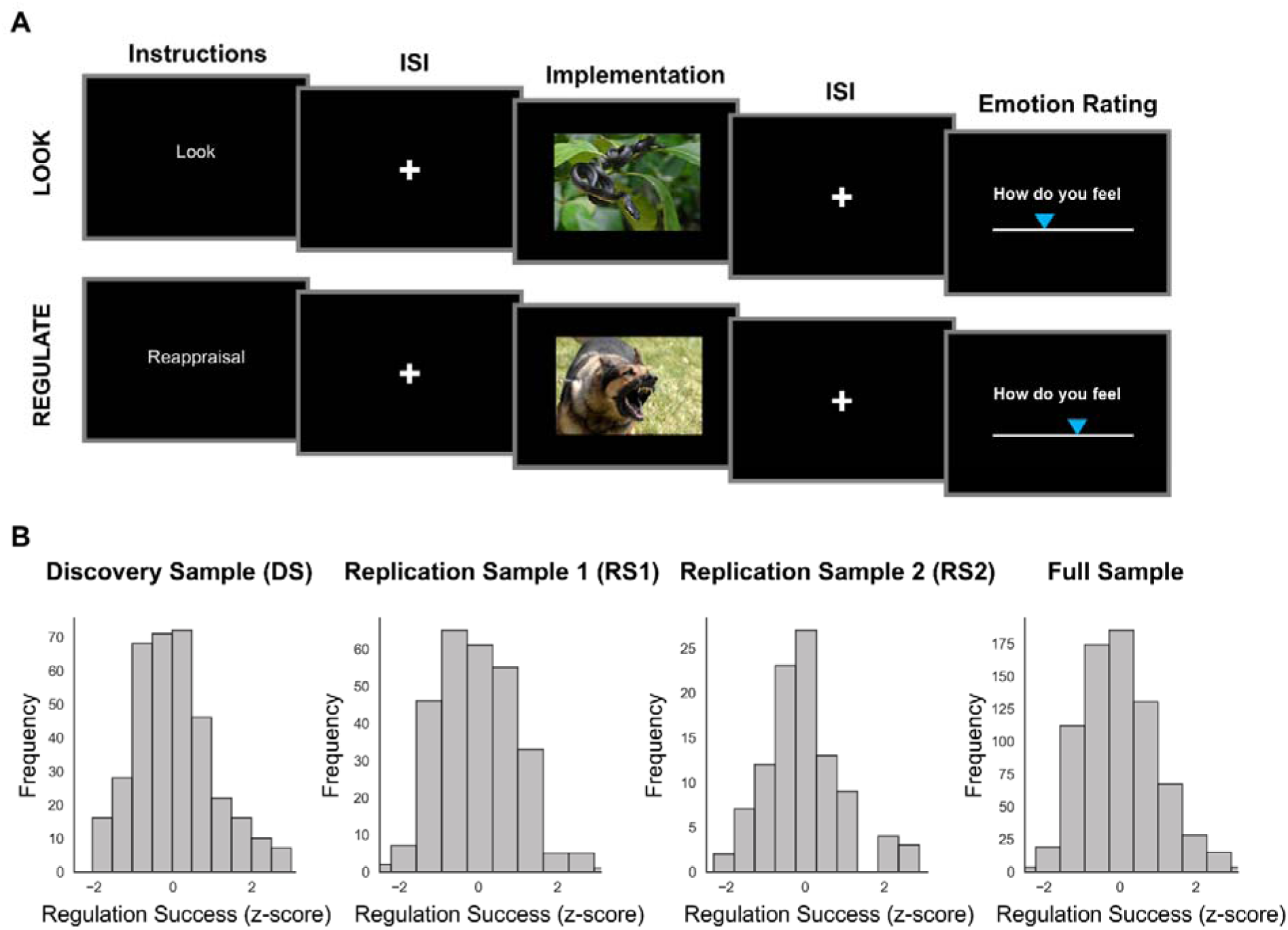
Emotion regulation task and distributions of regulatory success. **A.** On each trial, participants were cued to either passively look at negative images (Look) or actively downregulate negative emotions using cognitive reappraisal (Regulate). After a jittered fixation period (inter-stimulus interval, ISI), a negative visual stimulus was presented (implementation phase) and participants subsequently rated their emotional state. **B.** Distributions of emotion regulation success scores in the discovery (DS), replication samples 1 and 2 (RS1, RS2), and full sample. For each participant, regulation success was calculated as the difference between mean emotional state ratings in regulate versus look trials, with higher positive scores indicating greater regulatory success. Scores were then z-normalized within each study to account for differences in rating scales across sub-samples (Table S2).

#### Real-World Emotional States

Participants in Study 10 of RS1, the only dataset with experience-sampling data, reported moderate levels of anxiety (Mean ± SD: 1.71 ± 0.50), stress (1.90 ± 0.53), and loneliness (1.55 ± 0.49) on a five-point scale over one week. Following prior work [59], we averaged these highly correlated measures (r’s > 0.59; Table S3) into an emotional state composite score for each individual (Mean ± SD: 1.72 ± 0.45; Figure S3). Participants also rated the valence of their ongoing thoughts (1 = negative, 5 = positive), which were averaged across probes for each participant (Mean ± SD: 3.41 ± 0.33). These participant-level measures allowed us to test whether the relationship between the emotion regulation signature and task-based regulatory ability extended beyond the laboratory to emotional experiences in daily life.

### Validation and Generalizability of the Emotion Regulation (ER) Signature

#### Primary Validation: Higher Signature Expression during Emotion Regulation than Emotion Generation

We first asked whether the recently developed ER signature [23] discriminated emotion regulation (Regulate) from emotion generation (Look) in independent data not used for the original signature validation (RS1 and RS2). Signature expression was quantified for each participant and condition by combining task-evoked, whole-brain activation patterns with the independently derived voxel weights of the ER signature, yielding two condition-specific absolute pattern expression scores (aPES) per individual (Figure 2). Consistent with the original validation [23], aPES were significantly higher during emotion regulation (Regulate; M ± SD = 0.93 ± 1.85) than emotion generation (Look; 0.78 ± 1.83; *Model 1*: β = 0.15, SE = 0.04, *t* = 3.60, 95% CI [0.07, 0.23], *p* < 0.001; Figure 3A). Thus, the whole-brain emotion regulation signature successfully differentiated the two task conditions in the independent sample.

**Figure 2.**
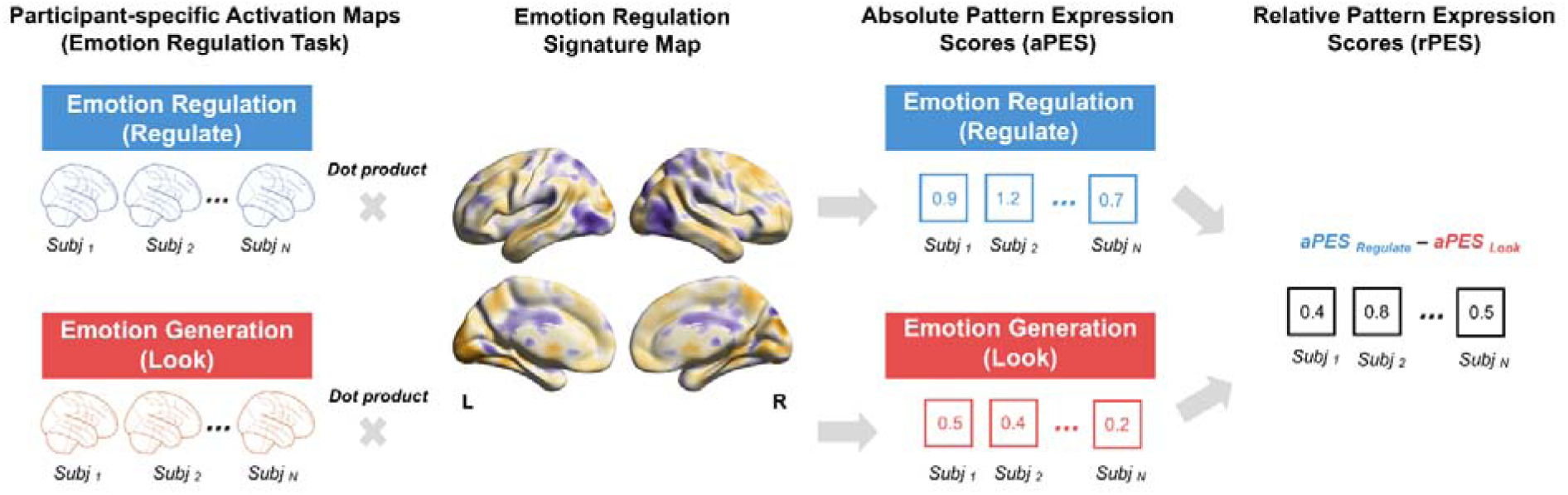
Flowchart of emotion regulation pattern expression computation. For each task condition (Regulate, Look), voxel-wise activation values from each participant’s contrast image were combined with the voxel weights of the independent ER signature using a dot-product operation. This yielded two absolute pattern expression scores (aPES) per participant, reflecting condition-specific signature expression in the ER task. Neural differentiation between the two conditions was subsequently quantified by calculating a relative pattern expression score (rPES) by subtracting estimated aPES scores for each participant.

**Figure 3.**
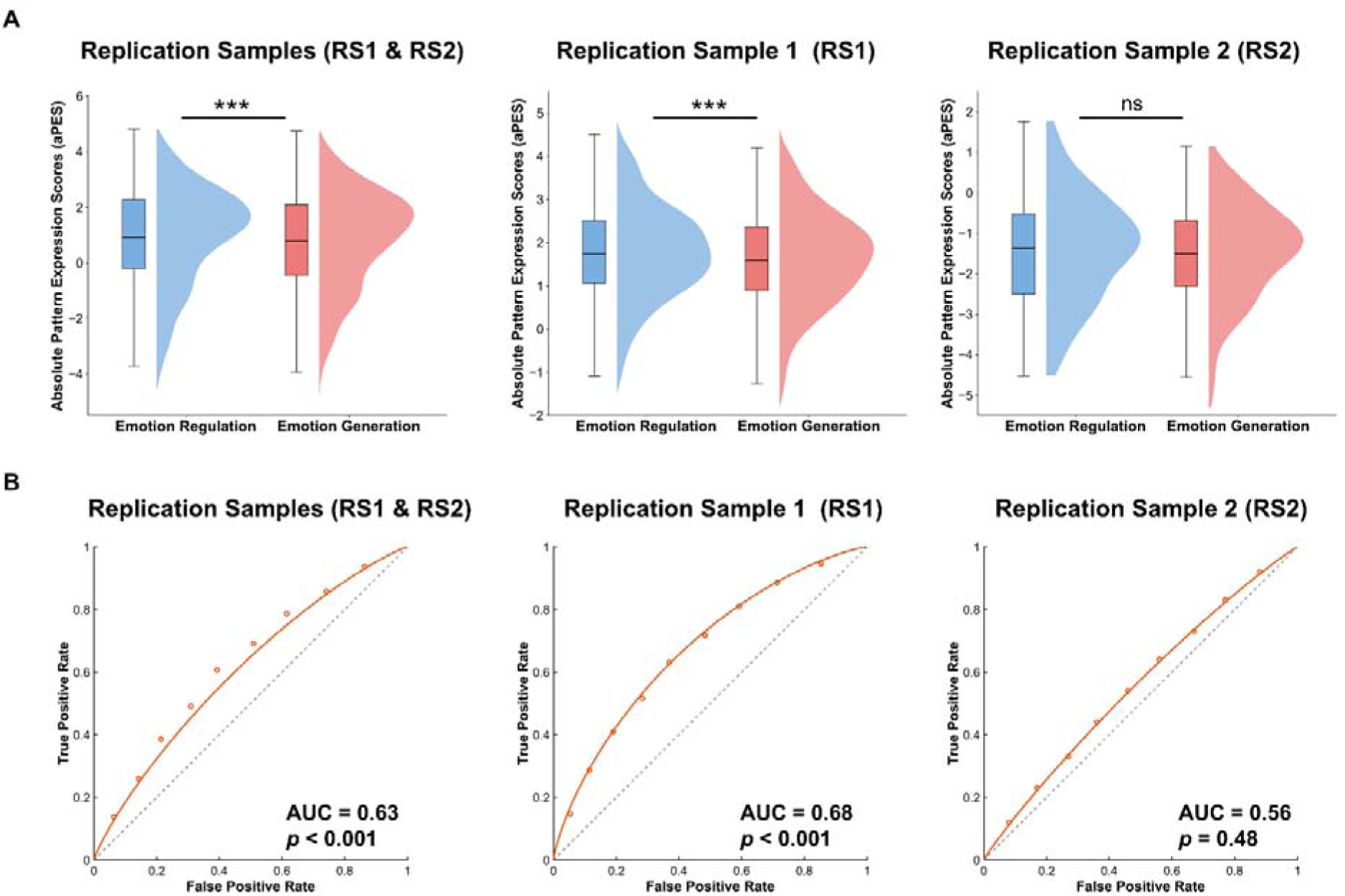
Emotion regulation signature expression discriminates emotion regulation from emotion generation. **A.** Absolute pattern expression scores (aPES) of the emotion regulation signature during emotion regulation (Regulate) and emotion generation (Look) in the combined (Left) and individual samples (Middle, Right) with data that independent of the original signature validation sample. The aPES were significantly higher during Regulate than Look conditions in the combined independent replication sample (RS1 and RS2) and RS1, but not in RS2 with the broader age range. **B.** Receiver operating characteristic (ROC) curves assessing the ability of the emotion regulation signature to discriminate Regulate from Look. Significant discrimination was observed in the combined sample (Left) and RS1 (Middle), whereas discrimination was weaker and nonsignificant in RS2, which spanned a broader age range (Right; see Figure S4 for supplemental age-stratified results). AUC, area under the curve. \*\**p* < 0.01; \*\*\**p* < 0.001; ns, nonsignificant.

To assess the consistency of this effect across the contributing datasets, we conducted supplemental analyses at the sample and individual study levels. The effect was significant in the RS1 dataset (β = 0.16, SE = 0.03, *t* = 4.70, *p* < 0.001; Figure 3A, Table S4) and in five of its eight individual studies (Table S5). In contrast, condition differentiation between emotion regulation and generation was not significant in the RS2 sample (β = 0.12, SE = 0.14, *t* = 0.91, *p* = 0.36), indicating weaker differentiation of signature expression between Regulate and Look conditions in this dataset with a broader age range (25–88 years) (Figure 3A).

#### Classification of Emotion Regulation versus Emotion Generation

We next used receiver operating characteristic (ROC) analysis as a complementary test of the signature’s ability to discriminate Regulate from Look conditions. In the independent, combined replication sample (RS1 and RS2), the signature significantly discriminated between the two conditions (AUC = 0.63, *p* < 0.001; Figure 3B). Consistent with the primary analysis, supplemental analyses at the sample level found that discrimination was significant in RS1 (AUC = 0.68, *p* < 0.001), but not in RS2 (AUC = 0.56, *p* = 0.48). These findings provide complementary evidence for the signature’s ability to distinguish emotion regulation from emotion generation in the independent sample, with stronger classification performance in RS1 than RS2. Overall, the primary and complementary validation analyses support replication of the signature’s condition-level expression across the independent datasets (driven by studies in RS1), while indicating weaker condition differentiation in RS2, which included participants across a wider age range. Supplemental exploratory age-stratified ROC results for RS2, may point towards a potential explanation for the weaker effect in RS2 (Figure S4).

#### Age-Related Effects in Absolute Signature Expression and Condition Differentiation

First, across the combined replication samples (RS1 and RS2), continuous age was negatively associated with absolute signature expression (aPES; *Model 1:* β = −0.02, SE = 0.005, *t* = −4.32, 95% CI [−0.03, −0.01], *p* < 0.001), indicating lower overall signature expression with increasing age. This association was also observed in both individual datasets (RS1 and RS2; Table S4).

### Relative Emotion Regulation Signature Expression Tracks Individual Differences in Regulation Success and Emotional Functioning in Daily Life

We next asked whether signature expression tracked individual differences in regulatory ability, both in the laboratory and in daily life. Following established approaches [17, 24], we calculated a relative Pattern Expression Score (rPES) for each participant, quantifying the degree to which whole-brain expression differentiated emotion regulation from emotion generation (aPES _Regulate_ – aPES _Look_; Figure 2). We first examined task-based regulation success across the full sample combining the DS, RS1, and RS2 datasets (n = 755), maximizing sample size and heterogeneity. We then tested whether this relationship generalized to real-world emotional experiences using experience-sampling data from Study 10 of the RS1 dataset (n = 55).

#### Task-Based Emotion Regulation Success

In the full sample, greater rPES was associated with greater emotion regulation success (*Model 2a*: β = 0.27, SE = 0.05, *t* = 5.02, 95% CI [0.17, 0.38], *p* < 0.001; R² _adj_ = 0.06; Table 2). Supplemental tests confirmed that this association was also observed within each independent dataset (DS: β = 0.34, SE = 0.11, *t* = 3.03, 95% CI [0.12, 0.57], *p* = 0.002, R² _adj_ = 0.03; RS1: β = 0.59, SE = 0.13, *t* = 4.57, 95% CI [0.33, 0.84], *p* < 0.001, R² _adj_ = 0.10; and RS2: β = 0.16, SE = 0.08, *t* = 2.07, 95% CI [0.01, 0.31], *p* = 0.04, R² _adj_ = 0.05; Figure 4A, Table 2), despite differences in sample characteristics, scanning protocols, and task implementation. Results of additional post-hoc analyses examining local signature expression within individual functional network parcellations (Yeo-7, [60]) are visualized in Figure S5.

**Figure 4.**
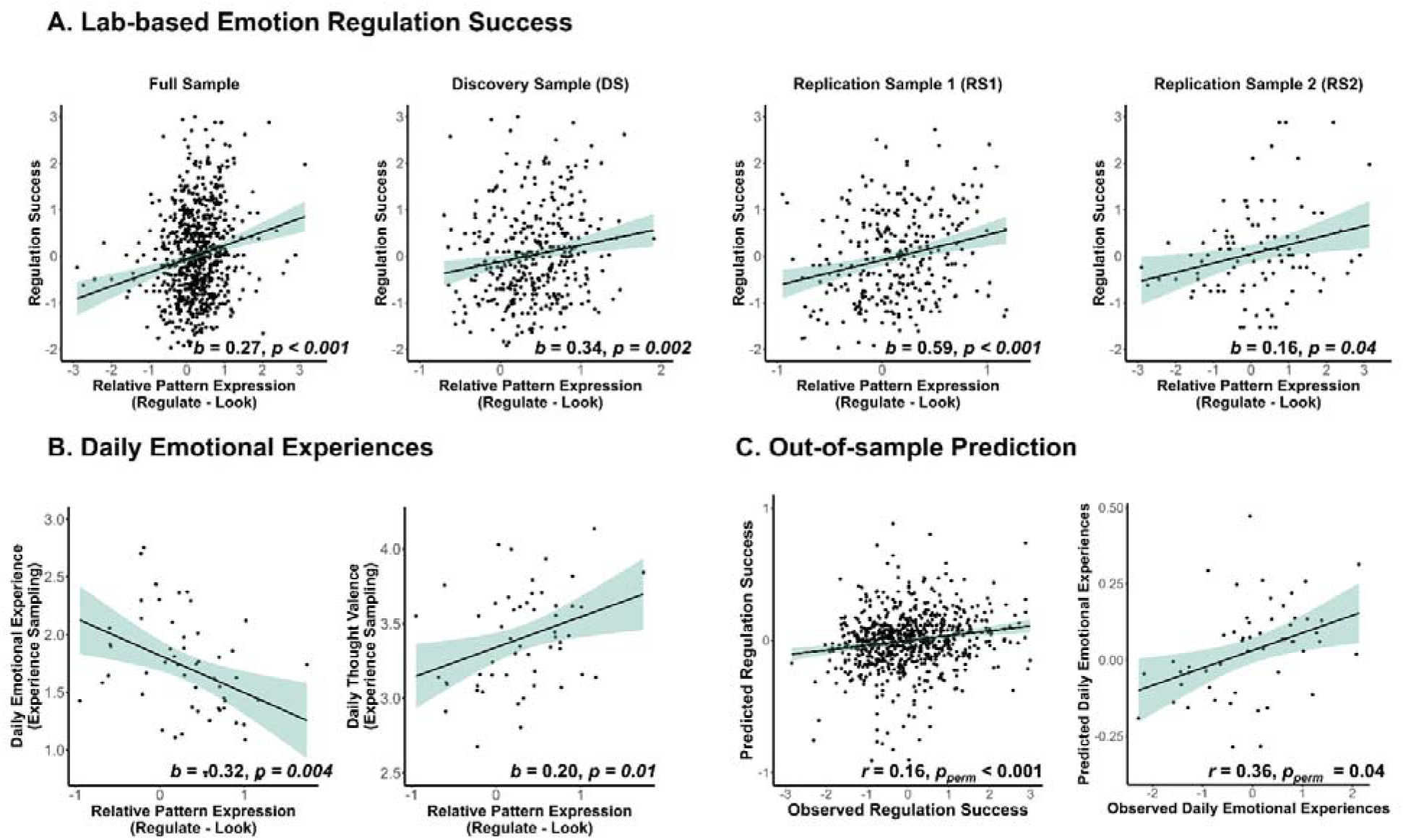
Relative signature expression predicts individual differences in regulation success and real-world emotional experiences. **A.** Participants with greater neural relative pattern expression scores (rPES) showed greater task-based emotion regulation success in the full sample and in each independent sample (DS, RS1, and RS2). **B.** Higher rPES were also associated with lower negative affect in daily life, indexed by a composite of self-reported anxiety, stress, and loneliness during week-long experience sampling (individual measures shown in Figure S6), and with more positive ongoing thoughts. **C.** Out-of-sample analyses showed that rPES-based models predicted individual differences in task-based emotion regulation success in left-out studies of the full sample (left) and real-world negative affect (right) in a left-out experience-sampling study in RS1.

**Table 2.** Relative pattern expression of emotion regulation signature reflects individuals’ regulation success in a standard emotion regulation task.

| **Predictor** | **Estimate (*SE*)** | ***95 % CI*** | ***t*** | ***p*** |
|---|---|---|---|---|
| *Full Sample (DS, RS1, RS2)* |  |  |  |  |
| rPES | 0.27 (0.05) | [0.17, 0.38] | 5.02 | < 0.001 |
| Emotional Reactivity | 0.01 (0.04) | [-0.08, 0.09] | 0.18 | 0.86 |
| Age | -0.001 (0.003) | [-0.01, 0.005] | -0.23 | 0.82 |
| Sex | -0.13 (0.07) | [-0.27, 0.01] | -1.83 | 0.07 |
| *Discovery Sample (DS)* |  |  |  |  |
| rPES | 0.34 (0.11) | [0.12, 0.57] | 3.03 | 0.002 |
| Emotional Reactivity | -0.03 (0.07) | [-0.16, 0.09] | -0.52 | 0.60 |
| Age | 0.004 (0.01) | [-0.01, 0.02] | 0.54 | 0.59 |
| Sex | -0.04 (0.10) | [-0.25, 0.16] | -0.41 | 0.68 |
| *Replication Sample 1 (RS1)* |  |  |  |  |
| rPES | 0.59 (0.13) | [0.33, 0.84] | 4.57 | < 0.001 |
| Emotional Reactivity | 0.04 (0.07) | [-0.10, 0.18] | 0.54 | 0.59 |
| Age | 0.001 (0.01) | [-0.02, 0.02] | 0.09 | 0.92 |
| Sex | -0.05 (0.12) | [-0.28, 0.19] | -0.50 | 0.65 |
| *Replication Sample 2 (RS2)* |  |  |  |  |
| rPES | 0.16 (0.08) | [0.01, 0.31] | 2.07 | 0.04 |
| Emotional Reactivity | 0.06 (0.13) | [-0.20, 0.32] | 0.46 | 0.65 |
| Age | -0.004 (0.01) | [-0.02, 0.01] | -0.68 | 0.50 |
| Sex | -0.07 (0.20) | [-0.31, 0.19] | -0.37 | 0.71 |
| Cognitive Functioning | 0.11 (0.08) | [-0.05, 0.26] | 1.33 | 0.19 |

*Note*: rPES, relative pattern expression of emotion regulation signature.

### Emotional Experiences in Daily Life

Greater rPES was also associated with more positive emotional experiences in daily life. Specifically, higher rPES predicted lower levels of the composite measure of anxiety, stress, and loneliness assessed during week-long experience sampling (*Model 2b*: β = −0.32, SE = 0.11, *t* = −2.95, 95% CI [−0.53, −0.10], *p* = 0.004, R² _adj_ = 0.13; Figure 4B). Post-hoc analyses confirmed that this association was evident across the individual components of the composite (Figure S6). Higher rPES was additionally associated with more positive ongoing thought valence (*Model 2c*: β = 0.20, SE = 0.08, *t* = 2.57, 95% CI [0.04, 0.36], *p* = 0.01, R² _adj_ = 0.12; Figure 4B; Table S7). Thus, stronger relative expression of the ER signature was associated not only with greater regulation success in the laboratory, but also with less negative emotional experiences and more positive thoughts in daily life.

#### Signature-Based Out-of-Sample Prediction of Emotion Regulation Success

As a robustness test of whether these associations generalized beyond the data used to estimate them, we next tested the predictive value of rPES using out-of-sample analyses. First, we performed leave-one-study-out cross-validation across the DS, RS1, and RS2 samples using *Model 2a.* Across left-out studies, predicted and observed regulation success were significantly correlated (*r* = 0.16, 95% CI [0.09, 0.23], *p_perm_* < 0.001, permutation test; Figure 4C), indicating that signature-based rPES provided out-of-sample prediction of individual differences in regulation success despite differences in task design, imaging parameters, and participant characteristics.

We next asked whether this predictive relationship generalized beyond the laboratory to emotional experiences in daily life. We trained the model on task-based regulation success in the DS, RS1, and RS2, excluding Study 10 of the RS1, and applied the resulting model to Study 10’s experience-sampling data. The model significantly predicted individual differences in the daily-life emotional state composite (reverse-coded to align with the direction of regulation success; *r* = 0.36, 95% CI [0.10, 0.57], *p_perm_* = 0.04, permutation test; Figure 4C; for supplemental results for individual measures, see Figure S7). Thus, a signature-based model derived from task-based emotion regulation generalized across independent datasets and, importantly, predicted individual differences in emotional experiences in the real world.

#### Condition-Specific Absolute Pattern Expression and Emotion Regulation Success

In a supplementary analysis, we examined whether the association between relative pattern expression (rPES) and regulation success was driven primarily by either condition-specific absolute pattern expression score (aPES _Regulate_ or aPES _Look_). Including both scores in the same model, higher aPES _Regulate_ predicted better regulation success, whereas higher aPES _Look_ predicted poorer success (aPES _Regulate_: β = 0.29, SE = 0.06, *t* = 5.10, 95% CI [0.18, 0.40], *p* < 0.001; aPES _Look_: β = −0.23, SE = 0.06, *t* = −3.96, 95% CI [−0.35, −0.12], *p* < 0.001; dataset-specific results in Table S8). These opposing associations indicate that better regulators showed both greater signature expression during regulation and lower expression during emotion generation. The same pattern emerged for daily-life emotional composite and thought valence scores (Table S9). Together, these findings support rPES as an index of neural differentiation between regulation and emotion generation.

#### Age-Related Variation in Relative Signature Expression and Regulation Success

We next examined whether any potential age-related variation in relative signature expression (rPES) is behaviorally meaningful. RS2 was particularly suited to this question because it was the only sample spanning a broad adult age range, with sufficient representation of young, middle-aged, and older adults (Figure S1). In RS2, greater age was associated with lower rPES (β = −0.03, SE = 0.01, *t* = −3.78, 95% CI [−0.04, −0.01], *p* < 0.001, R² adj = 0.13; Figure 5A). Nevertheless, rPES remained positively associated with regulation success (β = 0.16, SE = 0.08, *t* = 2.07, 95% CI [0.01, 0.31], *p* = 0.04; Table 2; Figure 5B), with no evidence that this association varied with age (Table S10). As previously reported in this dataset [19], regulation success in RS2 also declined with age (*r* = −0.25, *p* = 0.007; Figure 5C). We therefore tested whether age-related variation in rPES statistically accounted for this association using mediation analysis. The indirect effect was significant (β = −0.004, SE = 0.001, 95% CI [−0.009, −0.001], *p* = 0.04; Figure 5D), whereas the direct association between age and regulation success was no longer significant after accounting for rPES. Together, these findings suggest that although relative signature expression decreases with age, it remains behaviorally relevant across adulthood. Moreover, age-related variation in rPES statistically accounted for part of the association between age and emotion regulation success.

**Figure 5.**
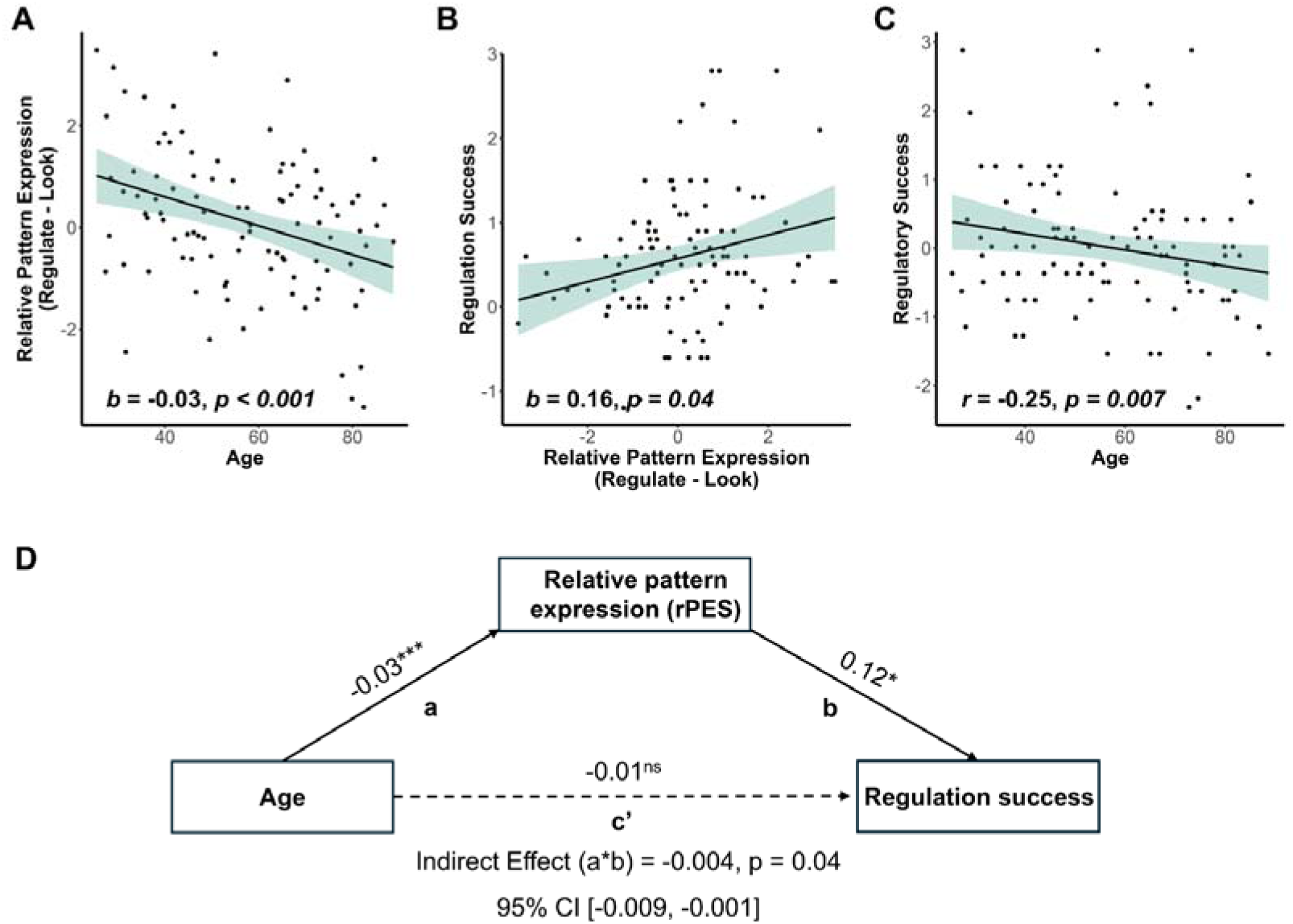
Age-related declines in relative pattern expression and its mediating role in regulation success. **A.** Greater age was associated with lower relative pattern expression scores (rPES) in RS2. **B.** Yet higher rPES remain associated with greater regulation success. **C.** Greater age was also associated with lower behavioral regulation success. **D.** Path *a* represents the association between age and rPES, path *b* the association between rPES and regulation success, and path *c*′ the direct association between age and regulation success after accounting for rPES. Solid arrows indicate statistically significant paths; dashed arrows indicate nonsignificant paths. The indirect effect was estimated using 5,000 bootstrap resamples. All paths were adjusted for sex and general cognitive functioning (MMSE). \**p* < 0.05; \*\*\**p* < 0.001.

#### Methodological Considerations for Detecting Individual Differences with Whole-Brain Signatures

Recent large-scale work has highlighted challenges in detecting individual differences in ER using established neural decoders [9]. This analysis included the two studies contributing to our discovery sample [48, 49], in which rPES was associated with regulation success (β = 0.34; Table 2). We therefore examined whether quantification choices and signature specificity influence the detection of brain–behavior associations. Normalizing activation maps to unit L2 norm before computing signature expression, emphasizing spatial configuration independently of overall brain responsivity, strengthened the association with regulation success (β = 0.27 vs. 0.15 for normalized vs. unnormalized condition maps). Estimating expression separately for each condition before differencing also yielded a stronger association than computing expression from the Regulate–Look contrast image (β = 0.27 vs. 0.12; all *p* < 0.001; Table S11). The association remained unchanged when controlling for negative emotion signature expression during Look trials (β = 0.27), suggesting that it did not simply reflect baseline affective responsiveness. Finally, neither a signature of picture-induced negative affect [15] nor a decoder trained to predict reappraisal success from task-based affective ratings [61] was associated with regulation success, even when expression was computed using the same normalized, condition-specific approach (Table S11). Although the latter was explicitly developed to predict reappraisal success, it was internally cross-validated within a single cohort, leaving its generalizability to independent samples uncertain. Together, these findings highlight the importance of both quantification choices and signature selection when using whole-brain patterns to capture individual differences in ER.

## DISCUSSION

Recent consortium evidence has questioned whether commonly used behavioral and neural indicators of reappraisal capacity converge or relate to canonical brain circuits implicated in emotion regulation (ER) [9]. This raises an important question for clinical and affective neuroscience: can brain activity reliably capture individual differences in ER that matter for everyday functioning? Here, we examined the generalizability and behavioral relevance of a previously established whole-brain ER signature [23] across three large samples. Three main findings emerged. First, the signature generalized across diverse studies and populations, extending beyond the Chinese sample in which it was originally developed to European and North American samples.

This is particularly relevant given evidence that culture shapes reappraisal and its neural correlates [62, 63]. However, its ability to distinguish emotion regulation from emotion generation was weaker in the age-diverse replication sample (RS2), suggesting that generalizability may depend partly on sample characteristics, including age. Second, and most importantly, relative signature expression (rPES) captured individual differences in ER success across all three datasets (N = 755), predicted regulation success in held-out studies. rPES was also associated with more favorable affective experiences in daily life, including lower anxiety, stress, and loneliness, and more positive thought. Third, although overall signature expression and its ability to distinguish regulation from emotion generation declined with age, the association between rPES and regulation success remained robust. Moreover, rPES statistically accounted for part of the age-related variation in regulation success. Together with recent consortium evidence that regional activation and conventionally computed signature expression do not track regulatory capacity [9], these findings suggest that individual differences in ER are reflected less in the magnitude of regional responses than in how the configuration of whole-brain activity shifts between emotional responding and regulation. Captured this way, a distributed signature tracked regulation success in the laboratory, predicted emotional experience in daily life, and remained informative across the adult lifespan.

### Distributed Neural Patterns Track Regulatory Ability and Everyday Emotional Functioning

Greater rPES was associated with better regulation success across three independent datasets, indicating that how distinctly whole-brain activity separates regulation from emotion generation captures variation in momentary regulatory ability. This extends multivariate signatures from identifying psychological states [18] to indexing how well people regulate their emotions. Together with evidence that large-scale reconfigurations along cortical gradients [13] and distributed regional contributions [10] predict regulation success, these results support the view that regulatory ability is reflected in coordinated activity across multiple brain systems rather than in single regions [5, 64, 65]. Notably, the association between brain signature expression and regulation success generalized across studies differing in task implementation, scanners, and populations, and models trained on laboratory data predicted regulation success in held-out studies [46, 66]. Models established in large datasets could therefore eventually be applied to smaller or clinical samples, although this remains to be tested.

Importantly, the association with rPES also extended beyond the laboratory. Participants with greater neural differentiation of signature expression, as captured in higher rPES values, reported lower anxiety, stress, and loneliness, as well as more positive ongoing thoughts in daily life. These findings provide initial evidence that neural differentiation, as captured in rPES values, during a controlled laboratory reappraisal task reveals individual differences in everyday emotional functioning. This link is particularly relevant for clinical translation: the value of a potential neural marker lies not simply in distinguishing experimental conditions, but in whether it captures meaningful variation in how people feel and function outside the scanner [13, 21, 22, 59, 67, 68]. Establishing such links represents an important step toward developing neural markers that connect laboratory measures of emotion regulation with real-world emotional functioning.

### Neural Configuration Beyond Overall Brain Responsivity

Our findings complement the NIDER consortium, which found that neither canonical prefrontal activity nor established signatures, including the ER signature used here [23], tracked reappraisal capacity [9]. A key difference lies in how signature expression was quantified. Normalizing condition-specific maps for overall magnitude emphasizes the spatial configuration of activity and reduces between-person variation in global BOLD amplitude, which NIDER identified as a pervasive confound [9, 69]. Estimating expression separately for regulation and emotion generation added further sensitivity: better regulators showed greater signature expression during regulation and lower expression during emotional responding, consistent with evidence that regulation success reflects the balance between regulatory and emotion-generating systems [10].

This does not mean that regional activity is uninformative; prefrontal responses mediate regulation success and its age-related decline [39, 57]. And because even well-powered brain–behavior associations tend to be small [70], our effect sizes do not by themselves establish an advantage of configuration-based indices. Rather, how distributed activity shifts between emotional responding and regulation provides complementary information about regulatory success, in the laboratory and in daily life. Connectivity and large-scale cortical organization offer further routes to characterizing this coordinated activity [11–13, 64, 65].

### Age-Related Changes in Signature Expression and Behavioral Relevance

Signature expression and its ability to distinguish regulation from emotional responding decreased with age. This may reflect age-related changes in reappraisal implementation, including alterations in cognitive control and broader brain organization [32, 37, 38, 44, 45]. One possibility is neural dedifferentiation, whereby brain representations become less selective across different demands [71–74]. Alternatively, age differences in strategy use, task engagement, or motivational priorities may affect how well a signature developed in young adults captures regulation in older adults. Our data cannot distinguish among these explanations. Importantly, weaker condition-level discrimination did not mean that the signature was behaviorally uninformative: rPES remained associated with regulation success in our age-diverse replication sample 2, and this association did not significantly vary with age. Thus, despite age-related declines in overall signature expression and condition-level discrimination, relative signature expression continued to capture individual differences in regulatory success across adulthood.

Moreover, age-related variation in rPES statistically accounted for part of the association between age and regulation success previously reported in this lifespan dataset [43]. This suggests that age-related differences in distributed neural differentiation may accompany variation in people’s regulatory ability, alongside changes in cognitive control, attention, and memory [41, 75, 76]. However, given the cross-sectional nature of the data, this indirect association does not establish a causal pathway or indicate whether neural changes precede behavioral changes.

### Clinical Implications and Future Directions

Translating neural signatures of ER into clinically useful biomarkers requires more than distinguishing emotion regulation from emotion generation at the group level. Indeed, previous work has shown that established whole-brain signatures can reliably distinguish emotional from neutral states without necessarily differentiating individuals with emotion dysregulation from healthy controls [77]. Our findings suggest several important directions for this work. First, candidate markers should capture distributed patterns of brain activity rather than rely exclusively on individual regions or canonical regulatory circuits, such as the prefrontal cortex or amygdala [9]. Recent work applying the picture-induced negative emotion signature (PINES) to cognitive reappraisal further illustrates the potential of distributed signatures to capture changes in emotional responding that are not readily apparent in regional activation [19]. Second, their behavioral relevance should be established against ecologically meaningful outcomes, including everyday emotional experiences assessed through experience sampling, rather than relying exclusively on laboratory performance, which may capture momentary affective states, or trait questionnaires, which may capture habitual tendencies rather than regulatory capacity [3]. Our findings provide an encouraging first step in this direction, although the associations with everyday anxiety, stress, and loneliness were examined in only one relatively small experience-sampling sample and require independent replication. Third, the generalizability of neural markers should be evaluated across diverse age groups and clinical populations, as both their discriminative properties and behavioral relevance may vary across the lifespan and in the presence of affective and psychiatric difficulties. Larger, more diverse lifespan samples and longitudinal designs will be important for establishing the reliability of these signatures over time and clarifying how neural and behavioral aspects of ER change together.

A further important question is whether neural signatures can capture changes in regulatory functioning following intervention. Initial evidence for this possibility comes from a study of cognitive reappraisal training in individuals with borderline personality disorder, in which training-related reductions in PINES expression were observed despite no significant corresponding changes in self-reported negative affect [20]. Relative signature expression may provide a candidate measure for tracking neural changes associated with cognitive-behavioral therapy, ER training, neurofeedback, or neuromodulation, whose effects may involve distributed network reorganization rather than the correction of a specific regional deficit [9]. Future studies should therefore examine whether signature expression changes following ER interventions and, critically, whether such changes predict improvements in everyday affective functioning. Establishing their predictive value for clinically meaningful outcomes, including treatment response, will be essential for determining whether whole-brain ER signatures can ultimately contribute to patient characterization or treatment selection. Independent validation in transdiagnostic clinical populations will be a crucial next step toward establishing their clinical utility.

## METHODS

### Participants

This study combines data from three large samples of participants who completed versions of a well-established emotion regulation (ER) task: a discovery sample (DS, *n* = 358; 176 females; age = 42.04 ± 6.96 years, range = 30–55), and two replication samples (RS1, *n* = 282; 171 females; age = 24.95 ± 7.47 years, range = 18–60; RS2, the Cambridge Centre for Ageing and Neuroscience sample [CamCAN], *n* = 115; 48 females; age = 55.98 ± 17.90 years, range = 25–88). Detailed demographic and study-specific information is presented in Table 1. All participants provided informed consent and received compensation for their participation (see original studies for details).

The DS comprised participants from two previously published fMRI studies [48, 49], whose data have subsequently been analyzed jointly [10]. RS1 combined data from eight independent ER studies [12, 13, 50, 51, 53–55, 78], which have likewise been analyzed jointly in previous work [13]. RS2 (CamCAN sample) [42] included a broader age range, allowing us to examine whether signature expression was stable across adulthood and whether individual differences in signature expression were associated with age-related differences in observed regulatory success in this sample.

One participant each from the DS and the RS1 was excluded because their regulation success scores exceeded three standard deviations from the respective sample mean, as identified using *NumPy* (v1.23.5) in Python. Moreover, following the exclusion criteria established in prior studies using the RS2 (CamCAN) sample [43, 79], 15 participants were excluded from this dataset because of hardware-related issues that interfered with stimulus presentation (i.e., difficulties seeing or hearing the stimuli) or because they did not understand the task instructions.

### Behavioral Paradigm and Measures

#### Emotion Regulation (Reappraisal) Task

All participants completed a version of a well-established ER task during fMRI scanning (Figure 1A) [12, 55–58]. Across all studies, on each trial, participants received an instruction cue to either passively view the upcoming negative emotional stimulus without regulating their emotional response (Look) or use cognitive reappraisal to decrease negative feelings (Regulate). Participants then viewed negative emotional stimuli, presented as images or videos depending on the study, while implementing the instructed strategy. Study-specific differences in stimulus modality, stimulus duration, and regulation period are summarized in Table 1. Image stimuli were selected from standardized emotional stimulus databases, including the International Affective Picture System [80], the Nencki Affective Picture System [81], and Emotional Picture Set [82] (see Table 1 for study details). Video stimuli used in Study 8 of the RS1 and the RS2 datasets were drawn from previously published ER paradigms [43, 54, 55, 58, 83].

Following stimulus presentation and a variable inter-stimulus interval (ISI; 1–8 s), participants reported their current emotional state using a study-specific rating scale (see Table S2). Ratings from the Look and Regulate conditions were used to derive the behavioral measure of regulation success for each participant, as described in the following section.

The DS and RS2 datasets additionally included a passive-viewing condition for neutral stimuli (Look Neutral), and the RS2 included a passive viewing condition for positive stimuli (Look Positive). These conditions were excluded from the present analyses because they were not available across all datasets and were not relevant to our primary aim of examining individual differences in negative emotion regulation success.

#### Emotion Regulation Success

Individual differences in behavioral emotion regulation success were quantified using participants’ self-reported emotional state ratings during the reappraisal task (Figure 1A). For each participant, regulation success was computed as the difference between mean ratings in the Regulate and Look conditions (Regulate − Look). Higher positive values indicated a greater reduction in negative affect during reappraisal relative to passive viewing. Thus, this contrast-based measure captures the extent to which participants were able to modulate their emotional responses during reappraisal relative to their unregulated responses to the same type of negative stimuli.

To account for variations in rating scale across studies (Table S2), regulation success scores were standardized (z-scored) separately within each study before being combined for further analyses. The resulting standardized measure was used as the primary behavioral index of participants’ emotion regulation success in the regression analyses described below.

#### Emotional Experiences in Daily Life (Experience Sampling)

To assess emotional experiences in daily life, a subset of participants from the RS1 dataset (Study 10, n = 55) completed a one-week experience sampling protocol using the Samply smartphone app [84]. Participants received five randomly timed prompts per day between 9:00 a.m. and 9:00 p.m. (minimum 2 hours apart) to complete a brief survey. A total of 1,717 surveys were completed (Mean ± SD: 31.31 ± 3.94 per participant, max = 35). In each survey, participants rated their perceived anxiety, stress, and loneliness right before the survey probe on 5-point Likert scales (“To what degree have you felt…”; “Not at all – Extremely”), capturing multiple facets of momentary emotional experiences. Intercorrelations among these measures are presented in Table S3.

Following prior work [59], anxiety, stress, and loneliness ratings were combined into a composite negative affective experience score at each measurement point. Participant-level mean composite scores (Mean ± SD: 1.72 ± 0.45) were then calculated across all completed prompts and used as the outcome variable in analyses examining whether signature expression during the laboratory task was associated with individuals’ typical emotional experiences in daily life.

In addition, participants also rated their emotional valence of thoughts immediately before each prompt on a 5-point Likert scale (1 = extremely negative, 5 = extremely positive). Participant-level mean thought-valence ratings were used to test whether associations between the neural emotion regulation signature expression in the lab and daily emotional experiences generalized to another measure of real-world affective experience.

#### Cognitive Functioning in the RS2 sample

Given the broad age range represented in the RS2 (CamCAN) sample, general cognitive functioning was assessed using the Mini-Mental State Examination (MMSE) [42]. MMSE scores were included as a covariate in the age-related analyses described below to account for individual differences in general cognitive functioning and to reduce the possibility that age-related variation in ER or its neural correlates could be attributable to differences in global cognitive functioning.

### MRI Data Analysis

Across all samples (DS, RS1, and RS2), analyses were conducted using GLM-derived contrast maps (see below). Contrast maps for the DS are publicly available on NeuroVault (https://neurovault.org/collections/16266/), whereas data for the RS1 were shared by the original authors (Study 10 available on GitHub, https://github.com/rainneuro/ER-signature-and-individual-differences; Studies 3 – 9 of the RS are available upon request). Access to the RS2 (CamCAN) sample can be requested from the Cambridge Centre for Aging and Neuroscience (https://cam-can.mrc-cbu.cam.ac.uk/). Below, we provide a brief overview of the fMRI acquisition, preprocessing, and GLM procedures; further study-specific details can be found in the original publications (Table 1) and Table S1.

#### Acquisition and Preprocessing

Table S1 provides an overview of the key fMRI acquisition parameters and preprocessing procedures across all studies. Data from the DS and RS1 were originally preprocessed using Statistical Parametric Mapping software implemented in MATLAB (SPM12 and SPM8; http://www.fil.ion.ucl.ac.uk/spm), while data from the RS2 were preprocessed using fMRIPrep (version 25.2.0, https://fmriprep.org/en/stable/). Despite minor differences in preprocessing pipelines across studies, the general procedures included slice-timing correction to account for differences in acquisition timing, spatial realignment using a six-parameter rigid-body transformation, co-registration to each participant’s T1-weighted anatomical image, normalization to standard Montreal Neurological Institute (MNI) space, and spatial smoothing.

#### General Linear Model (GLM)

To characterize whole-brain activation patterns during the two main conditions of the emotion regulation task (Look and Regulate), a first-level GLM was estimated for each participant. The model included regressors representing 1) R1: the emotional stimulus presentation period for all Look trials, 2) R2: the emotional stimulus presentation period for all Regulate trials, 3) R3: the instruction cue period, and 4)

R4: the emotional state rating period. Regressors were modeled using boxcar functions with durations corresponding to the respective task phases and convolved with the canonical hemodynamic response function (HRF). Because trial timing varied across studies (Table 1), regressor durations were defined according to each study’s specific task design. Nuisance regressors included the six estimated head-motion parameters (three translations and three rotations), as well as run-specific constants where applicable. For further details, see original study descriptions.

For each participant, the GLM was used to generate separate contrast maps comparing Look and Regulate with the implicit baseline. These maps captured participant-specific estimated whole-brain activation patterns associated with emotional generation (Look) and cognitive reappraisal (Regulate), respectively, and served as inputs for the subsequent computation of condition-specific ER signature expression (see below).

### Emotion Regulation Signature Expression Analysis

#### Signature Expressions During Emotion Regulation (Regulate) and Emotion Generation (Look)

We calculated the expression of a recently developed whole-brain multivariate emotion regulation signature [23] using fMRI data from the ER task (middle panel of Figure 2) (https://github.com/h-psy/fMRI_studies/tree/main/NERS). Following previous work on multivariate brain signatures [24], we first calculated absolute pattern expression scores (aPES) separately for each task condition using the Canlab toolbox (MATLAB R2022b). Participant-specific contrast maps for emotion regulation (Regulate > baseline) and emotion generation (Look > baseline; see GLM section above) were normalized to unit L2-norm using Canlab’s *rescale* function. This normalization preserved the spatial configuration of activation while reducing the influence of differences in overall signal magnitude across participants. The normalized contrast maps were then resampled into the signature space using affine transformations (translation, rotation, scaling, and shearing) and trilinear interpolation with Canlab’s *resample_space* function. For each participant and task condition, aPES were subsequently computed as the dot product between the signature weights and the corresponding contrast map using Canlab’s *apply_mask* function. The resulting scalar value reflects the degree of spatial correspondence between the condition-specific activation pattern and the multivariate emotion regulation signature. This procedure was applied to both the emotion regulation signature and an independent multivariate negative emotion signature developed by the same previous work [23] (https://github.com/h-psy/fMRI_studies/tree/main/NERS). The former yielded two aPES values for each participant, indexing signature expression during emotion regulation (Regulate) and emotion generation (Look), whereas the latter was computed for the Look condition only and included as a covariate in subsequent analyses to account for individual differences in baseline emotional reactivity. Figure 2 provides an overview of the signature expression computation procedure.

#### Validation and Generalizability of the Emotion Regulation Signature

##### Primary Validation Analysis

To test whether the ER signature generalized beyond the data used for its original validation [23], we first examined whether signature expression discriminated emotion regulation (Regulate) from emotion generation (Look) in the independent, combined replication samples (RS1 and RS2).

We tested the a-priori hypothesis that signature expression would be greater during emotion regulation than emotion generation (Regulate > Look) using a linear mixed-effects model (LMM; *lmer* function, R version 4.3.3) [85]. Absolute pattern expression scores (aPES) served as the outcome variable, with condition (Regulate, Look) as the primary predictor, coded as Look = 0 and Regulate = 1 (reference = Look). Continuous age (in years) and categorical sex at birth (coded as Female = 0 and Male = 1, reference = Female) were included as covariates. To account for repeated observations within participants and heterogeneity in the condition effect across study-specific datasets, the model included a random intercept for participant and a random intercept and slope for study ID (*Model 1*: aPES ∼ condition + age + sex + (1|participant ID) + (condition|study ID)). A positive condition effect was interpreted as greater signature expression during emotion regulation than emotion generation.

##### Study-Level Robustness Analyses

To characterize the consistency of the condition effect across the heterogeneous datasets contributing to the RS1 and RS2, we conducted supplemental analyses separately within each study. For each study, we fit an LMM comparing aPES between the Regulate and Look conditions using the corresponding fixed-effects structure of the primary model (*Model 1*).

##### ROC Classification Analysis

As a complementary test of signature-based discrimination, we conducted receiver operating characteristic (ROC) analyses using the *roc_plot* function in the CANlab toolbox (MATLAB R2022b). Whereas the primary LMM tested whether mean aPES differed between Regulate and Look conditions, ROC analysis assessed the ability of aPES to discriminate the two conditions across decision thresholds. aPES values from Regulate trials were treated as the positive class and those from Look trials as the negative class. Classification performance was quantified as the area under the ROC curve (AUC), with AUC values above 0.50 indicating greater-than-chance discrimination. ROC analyses were conducted in the combined independent RS1 and RS2 sample and separately within the individual RS1 and RS2 samples.

##### Age-Related Effects in Signature Expression

To characterize age-related variation in signature expression, we examined the association between continuous age and aPES using the same LMM specified for the primary validation analysis (see above). Age was modeled as a continuous variable while retaining condition and sex as covariates and participant and study-level random effects. We first examined the age effect in the combined independent replication sample (RS1 and RS2), and then repeated the analysis separately within each dataset.

Next, given the broad age range represented in the RS2 (Figure S1), we additionally conducted a supplementary age-stratified ROC analysis to descriptively characterize signature discrimination across adulthood. RS2 participants were categorized as young adults (18–44 years, n = 29), middle-aged adults (45–65 years, n = 32), or older adults (≥65 years, n = 39), consistent with adult lifespan divisions used in previous work [86, 87]. ROC analyses were repeated separately within each age group. These analyses were intended to characterize potential age-related variation in classification performance rather than to formally test differences in AUC between age groups. For completeness, the same descriptive age-stratified ROC analyses were conducted in the RS1, which included young and middle-aged but no later-adulthood participants (Figure S1). Note, however, that due to the small number of middle-aged adults in this sample, these supplemental results need to be interpretated with great caution.

#### Linking Relative Pattern Expression with Individual Differences in Regulation Success and Real-World Emotional Experiences

Following previously established approaches [17, 24], we quantified the relative expression of the emotion regulation signature using a relative pattern expression score (rPES), calculated for each participant as the difference between absolute pattern expression during emotion regulation and emotion generation (rPES = aPES _Regulate_ − aPES _Look_; Figure 2). Higher rPES values therefore indicate greater neural differentiation in signature expression between the two task conditions. We first examined whether rPES was associated with individual differences in task-based emotion regulation success across the full sample (DS, RS1, and RS2). We then tested whether relative signature expression was associated with emotional experiences in daily life using experience-sampling data from Study 10 of the RS1.

##### Task-Based Emotion Regulation Success

We fitted linear mixed-effects models (LMMs; *lmer* function, R version 4.3.3) with participant-specific regulation success scores as the dependent variable and rPES as the primary predictor. To account for individual differences in baseline emotional reactivity, we included aPES from an independent multivariate negative emotion signature [23] during the Look condition as a covariate. Age and sex at birth were also included as covariates, and study ID was modeled as a random effect with a random slope for rPES (*Model 2a*: regulatory success ∼ rPES + emotional reactivity + sex + age + (rPES|study ID)). The model was first estimated in the full sample (DS, RS1 and RS2) and then separately within each dataset as a robustness check. Because RS2 comprised a single study, the corresponding model omitted the study-level random effect and additionally included general cognitive functioning (MMSE) as a covariate.

As a supplementary analysis, we also examined whether the association between rPES and regulation success reflected expression during one or both task conditions. We therefore repeated the corresponding models including both aPES _Regulate_ and aPES _Look_ simultaneously as predictors, allowing their unique associations with regulation success to be estimated while controlling for one another.

In an ancillary exploratory analysis, we examined the contributions of individual functional networks to the association between whole-brain ER signature expression and regulation success. We applied the Yeo-7 functional network parcellation [60] to the ER signature and participant-specific contrast maps and calculated network-specific relative pattern expression scores (rPES) as the magnitude-normalized difference in signature expression between Regulate and Look conditions. We then tested associations between network-specific rPES and regulation success using linear mixed-effects models following *Model 2a*, controlling for age, sex, and emotional reactivity, with study as a random intercept. Results were FDR-corrected across the seven networks.

##### Emotional Experiences in Daily Life

To examine whether relative signature expression was associated with individual differences in emotional functioning beyond the laboratory, we used experience-sampling data from Study 10 of the RS1 (n = 55). Participant-level mean scores for the anxiety, stress, and loneliness measures were combined into a negative emotional state composite, and thought valence was averaged across experience-sampling probes for each individual. We fitted general linear models (*lm* function, R version 4.3.3) with the negative emotional state composite as the outcome, rPES as the primary predictor, and age and sex as covariates (*Model 2b*: negative emotional experiences ∼ rPES + age + sex). A complementary model repeated the analysis for thought valence in daily life (*Model 2c*: thought valence ∼ rPES + age + sex).

##### Signature-Based Out-of-Sample Prediction

To assess whether the association between relative signature expression and regulation success generalized to data not used to estimate the association, we conducted two out-of-sample prediction analyses. First, we performed leave-one-study-out cross-validation across the DS, RS1, and RS2 samples using the task-based regulation-success model (*Model 2a*). In each iteration, one study was held out, the model was fitted to all remaining studies, and the fitted model was used to predict task-based emotion regulation success in participants from the left-out study (as implemented using “*lmer*” and “*predict*” functions in R, v4.3.3). Prediction performance was evaluated by correlating predicted and observed regulation success scores across participants in the held-out studies. Statistical significance was assessed using a permutation test with 5,000 iterations, in which regulation-success scores were randomly shuffled to generate an empirical null distribution of prediction accuracies.

Second, we tested whether the relationship between rPES and laboratory regulation success generalized to real-world emotional experiences. We fitted the task-based regulation-success model (*Model 2a*) using the DS, RS1, and RS2 samples while excluding Study 10 of the RS1, the only dataset with real-world experience-sampling measures. The resulting model coefficients were then applied to rPES values from participants in Study 10 to generate predicted daily-life emotional state scores. Observed emotional state scores were reverse-coded to align with the direction of task-based regulation success (i.e., higher scores indicated more favorable emotional experiences). Prediction performance was evaluated by correlating predicted and observed participant-level emotional state composite scores, with statistical significance assessed using 5,000 permutations.

##### Age-Related Analyses of Relative Pattern Expression and Individual Differences in Regulation Success

To characterize age-related variation in the individual-difference relevance of the signature, analyses of rPES and regulation success were restricted to the RS2 sample, the only dataset with sufficient representation across young, middle, and later adulthood (Figure S1). We first examined whether rPES varied continuously with age by fitting a linear regression model with rPES as the dependent variable and age as the primary predictor, controlling for sex at birth and general cognitive functioning (MMSE).

We next examined whether the association between rPES and regulation success varied as a function of age by extending the RS2 regulation-success model to include the age × rPES interaction. The model included rPES, age, their interaction, emotional reactivity, sex, and MMSE as predictors.

Finally, we tested whether rPES statistically mediated the previously observed association between age and regulation success in the RS2 using structural equation modeling implemented with the *lavaan* package in R (version 4.3.3) [88]. Continuous age was entered as the predictor, rPES as the mediator, and emotion regulation success as the outcome. Sex at birth and MMSE were included as covariates in all paths. The indirect effect of age on regulation success through rPES was estimated using 5,000 bootstrap resamples, with the 95% confidence interval used to evaluate the indirect association.

#### Supplementary Analyses of Methodological Choices and Signature Specificity

To examine how methodological choices and signature specificity influenced brain-behavior associations, we conducted supplementary analyses in the full sample (N = 755) using the LMM framework described above to assess associations with individual differences in regulation success (*Model 2a*). First, we compared relative pattern expression scores (rPES) computed from L2-normalized versus unnormalized condition-specific activation maps. We also compared these scores with absolute pattern expression scores (aPES) computed directly from participant-specific Regulate–Look contrast images. Next, we repeated the primary model (*Model 2a*) with and without the negative emotion signature expression covariate to assess the influence of baseline emotional reactivity. Finally, to further examine signature specificity, we calculated the participant-specific rPES for two independently developed brain signatures: a brain signature of picture-induced negative affect [15] and one trained to predict individual differences in reappraisal success based on affective ratings [61]. Two modified versions of Model 2a then examined their behavioral relevance in our data.

## Acknowledgement

This work was supported by National Science and Engineering Research Council of Canada (NSERC [https://nserc-crsng.canada.ca/en], to A.T.) and the Social Sciences and Humanities Research Council of Canada (SSHRC [https://sshrc-crsh.canada.ca/en.aspx], to A.T). These funders played no role in the study design, data collection and analysis, decision to publish, or preparation of the manuscript.

