## Supplemental materials for "A Distributed Whole-Brain Signature Tracks Individual Differences in Emotion Regulation Success Across the Laboratory, Daily Life, and Adulthood"

Ruien Wang, [ruien.wang@queensu.ca](mailto:ruien.wang@queensu.ca)

Anita Tusche, [anita.tusche@queensu.ca](mailto:anita.tusche@queensu.ca)

**Supplemental Figures**

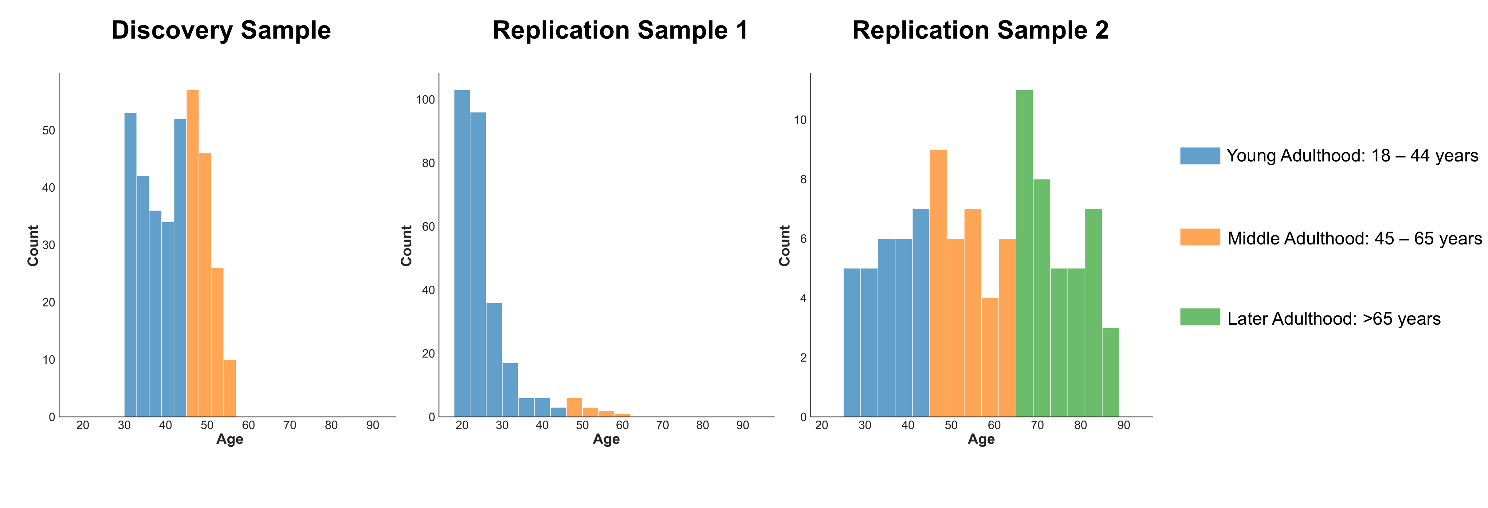

**Figure S1.** Histogram of sample-specific age distributions. Blue bars display the number of young adults between 18-44 years (DS: n = 218; RS1: n = 268; RS2 n = 29), middle-aged adults between 45-65 years (DS: n = 140; RS1: n = 13; RS2: n = 32), and late adulthood aged over 65 years (DS: n = 0; RS1: n = 0; RS2: n = 39).

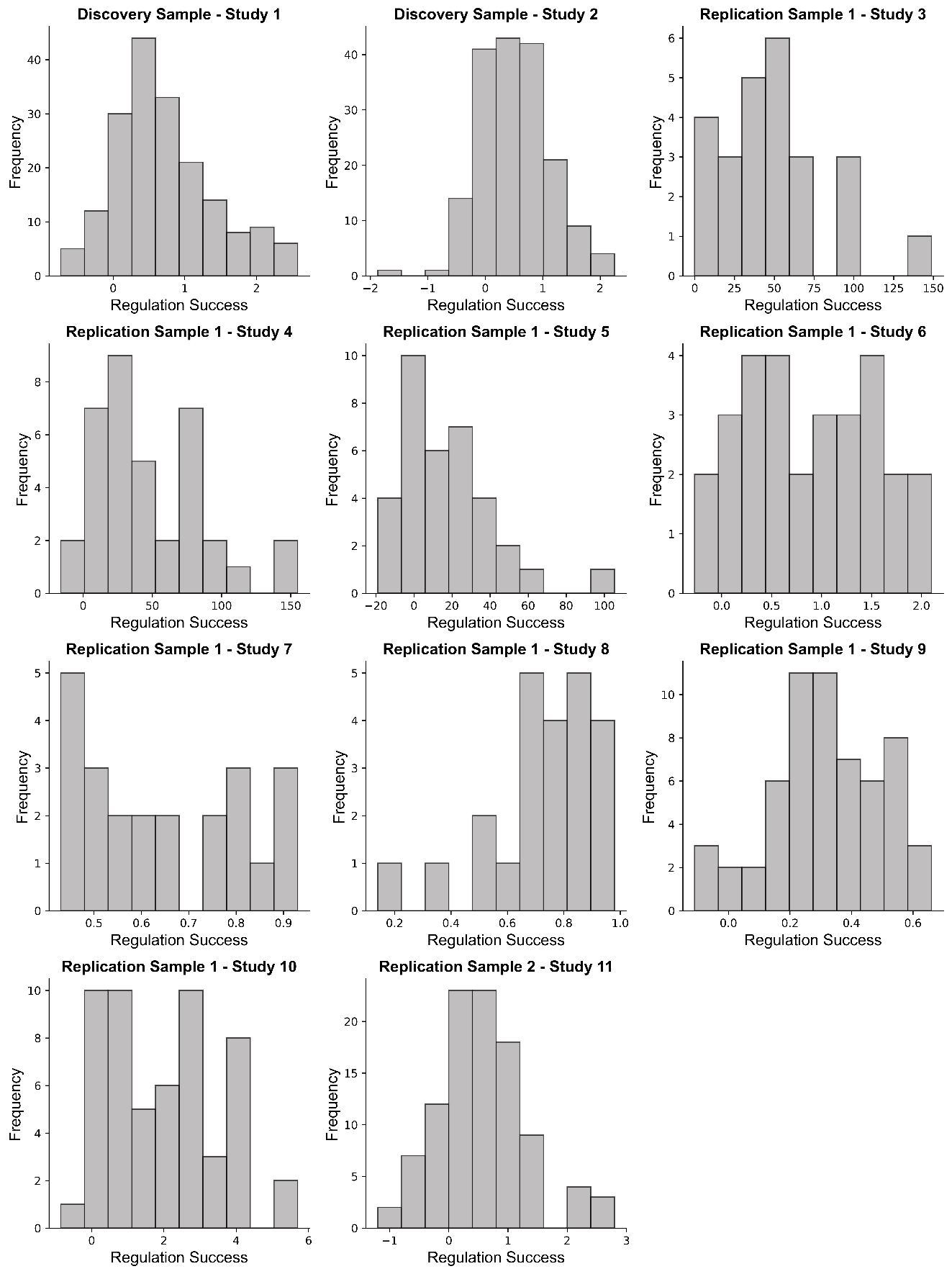

**Figure S2.** Histograms of study-specific, unstandardized regulation success scores in the discovery and replication samples.

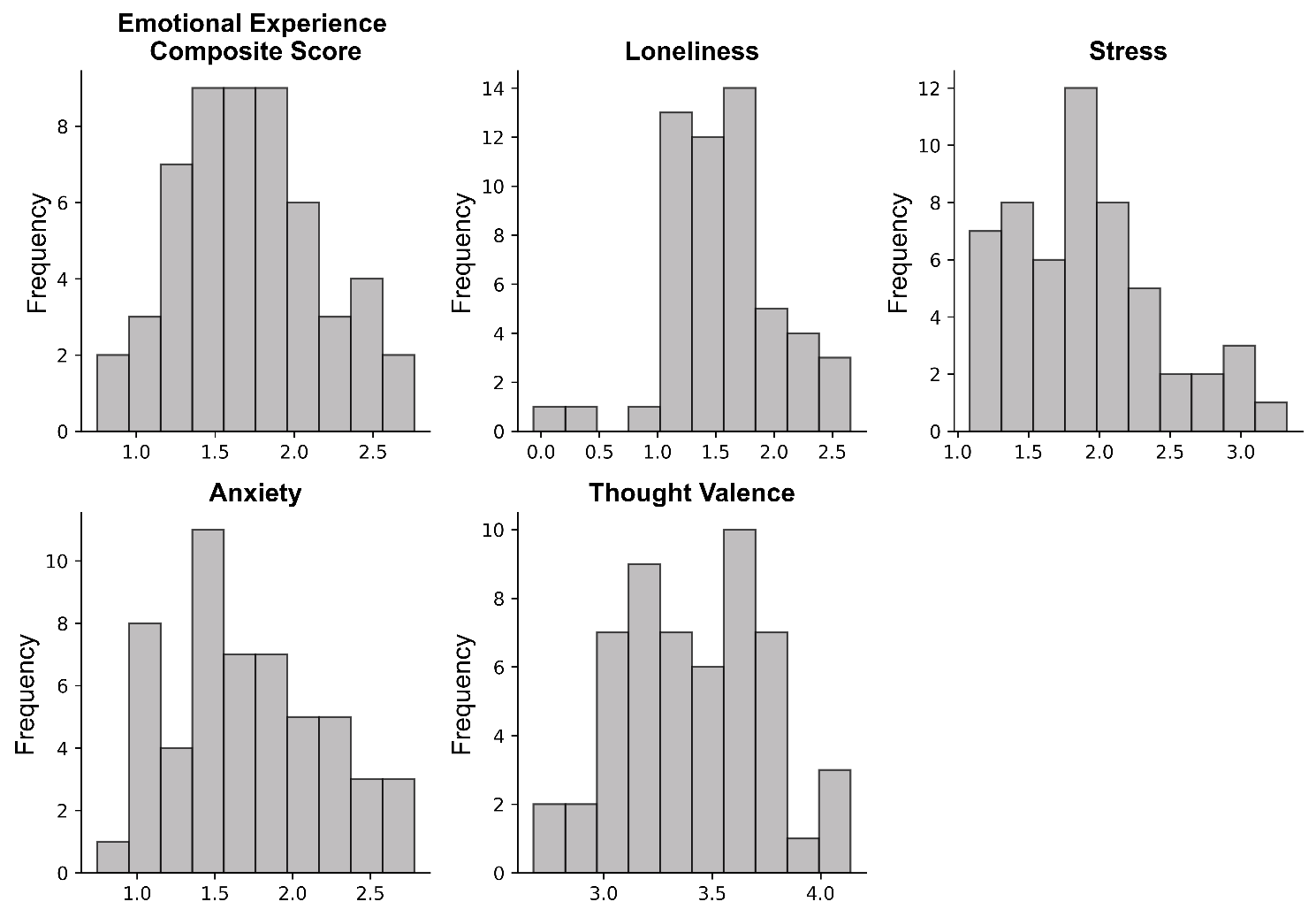

**Figure S3**. Histograms of real-world emotional experience measures (measured on a 5-point scale) in the experience sampling sample within study 10 of the replication sample 1 (RS1). Emotional experience composite score is an aggregated measure averaged across participant-specific self-reported loneliness, stress, and anxiety.

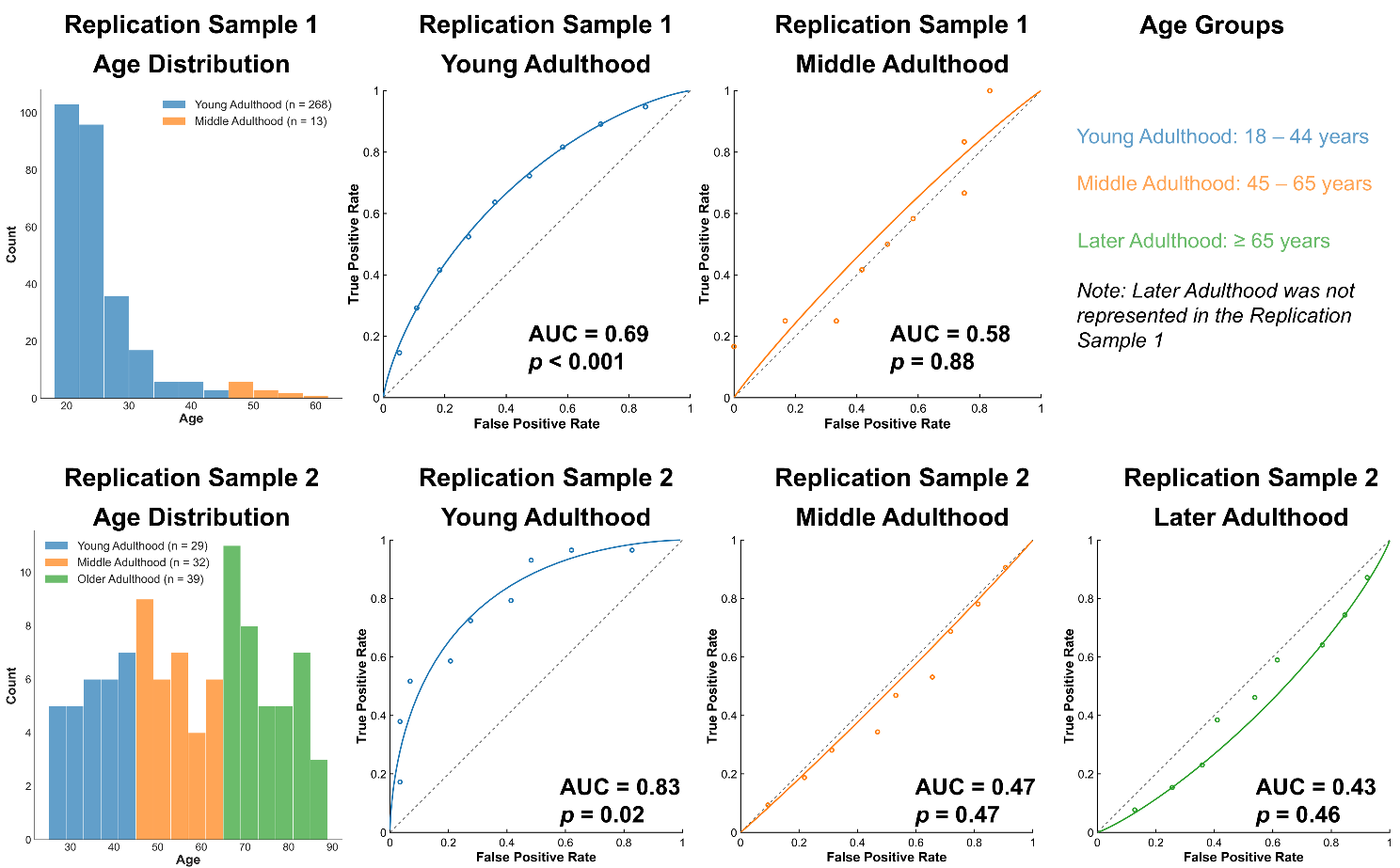

**Figure S4.** Age-stratified ROC curves in the replication samples (RS1 & RS2). Exploratory analyses descriptively characterized age-related variation in signature-based discrimination by examining ROC performance across three age groups (young [18–44 years], middle-aged [45–65 years], and later adulthood [≥ 65 years]), based on established adult lifespan divisions (Halloran, 2024, *Journal of patient-centered research and reviews*; Mehta et al., 2020, *American Psychologist*). In RS1, the signature significantly discriminated between Regulate and Look conditions in young adults (AUC = 0.69, p < 0.001, n = 268), but not in middle-aged adults (AUC = 0.58, p = 0.88, n = 13). However, the small number of middle-aged participants in RS1 warrants considerable caution when interpreting this finding. In RS2, which covered the full adult age range, the signature significantly discriminated between Regulate and Look conditions in young adults (AUC = 0.83, p = 0.02), but not in middle-aged or older adults (AUCs = 0.47 and 0.43, respectively).

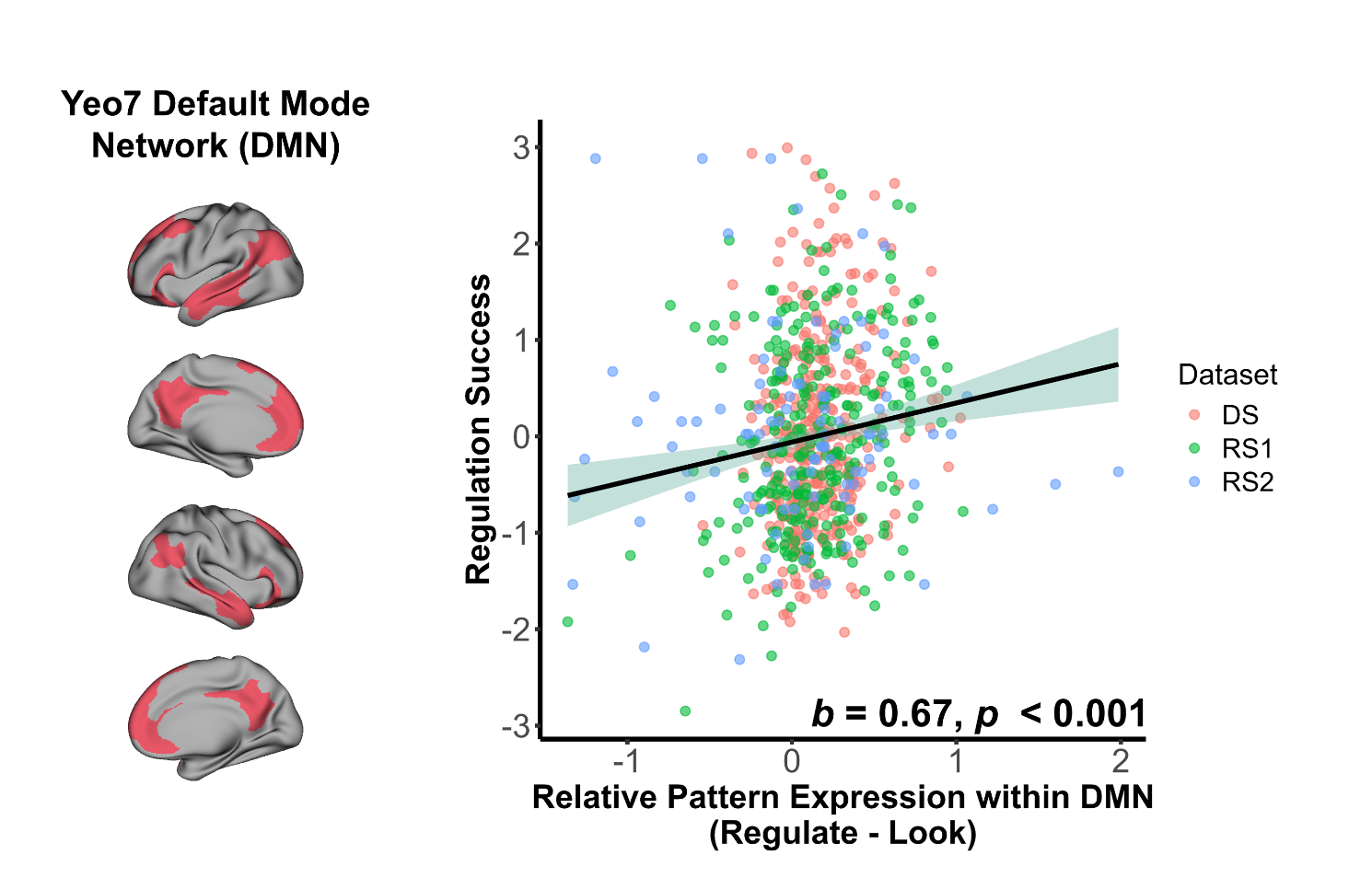

**Figure S5.** Relative pattern expression (rPES) within the DMN was associated with individual differences in task-based regulation success. Post hoc analyses using the Yeo-7 functional network parcellation (Yeo et al., 2011, *Journal of Neurophysiology)* revealed that rPES within the default mode network (DMN) was significantly associated with individual differences in regulation success in the full sample (*β* = 0.67, SE = 0.14, *t* = 4.95, 95% CI [0.40, 0.93], *p* < 0.001, FDR-corrected across 7 networks), whereas no significant associations were observed in the other six networks (all *p*’s > 0.21). Control analyses using size-matched random parcels suggested that this association was not driven by the larger number of voxels within the Yeo DMN network. While speculative, these findings align with a meaning-construction account of effective emotion regulation and suggest a potential link between DMN-mediated meaning construction and individual differences in regulatory success.

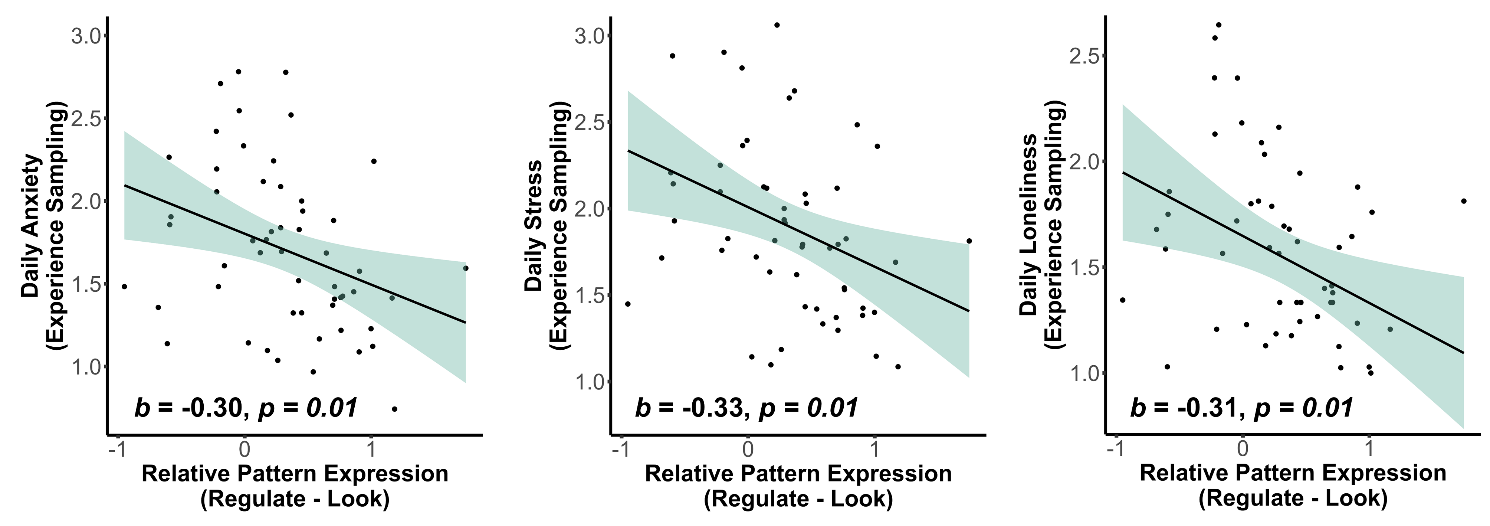

**Figure S6.** Relative pattern expression (rPES) was associated with individual differences in various aspects of real-world emotional experiences. Greater rPES were associated with lower anxiety (*β* = -0.30, SE = 0.12, *t* = -2.51, 95% CI [-0.54, -0.06], *p* = 0.01), stress (*β* = -0.33, SE = 0.13, *t* = -2.67, 95% CI [-0.58, -0.10], *p* = 0.01) and loneliness (*β* = -0.31, SE = 0.12, *t* = -2.63, 95% CI [-0.55, -0.10], *p* = 0.01).

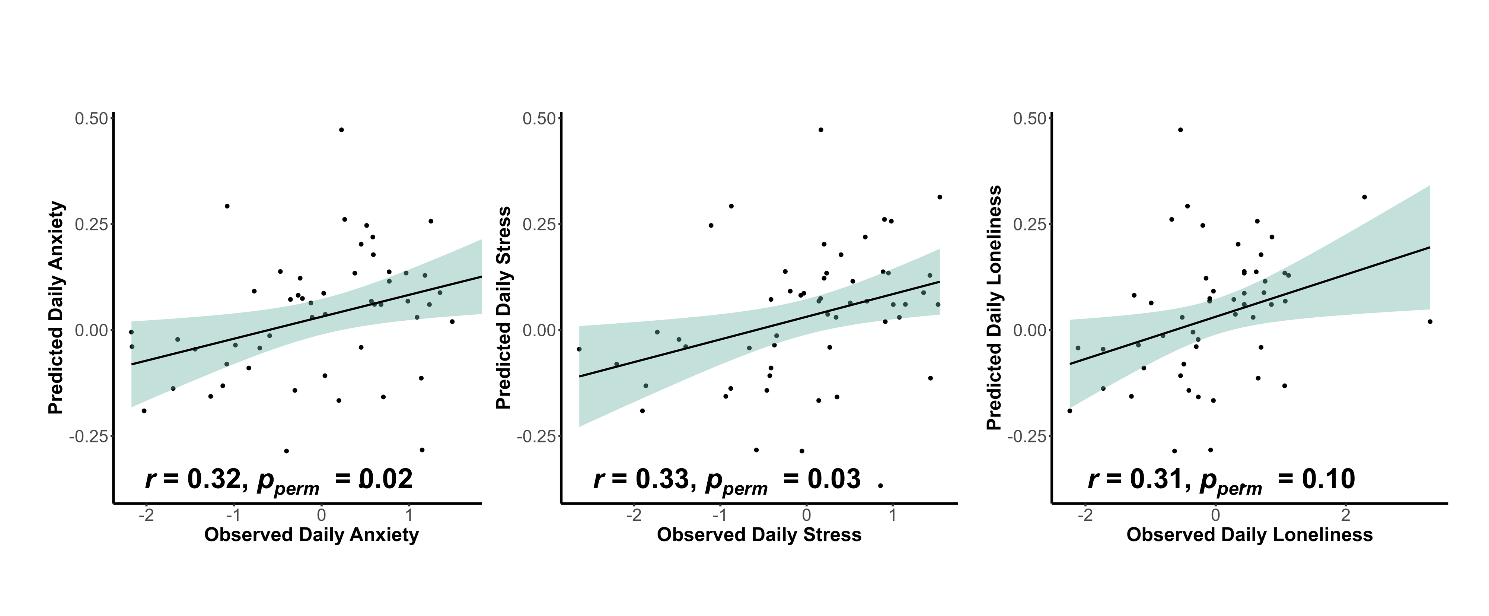

#### **Figure S7.** Out-of-sample signature-based prediction of real-world anxiety, stress and loneliness.

### **Supplemental Tables**

#### **Table S1.** Overview of the study-specific MRI acquisition parameters and preprocessing of fMRI data.

| **Study** | **Scanner** | **Ethics (Approval Number)** | **EPI Sequence** | **Processing Details** |
| --- | --- | --- | --- | --- |
| Discovery Sample (DS) | | | | |
| 1 | Siemens 3T Trio | IRB of The University of Pittsburgh (07040037) | TR = 2000 ms, TE = 28 ms, matrix size 64 * 64, voxel size 3 * 3 * 3 mm, flip angle = 90°, field of view = 205 * 205 mm | SPM 12; slice-time correction, realignment to the first image, coregistration to the respective structural image of the participant, spatial normalization to the standard EPI template (2*2*2 mm voxels, Montreal Neurological Institute, MNI), and smoothing with an isotropic Gaussian kernel (6 mm full-width at half-maximum). |
| 2 | Siemens 3T Trio | IRB of The University of Pittsburgh (07110287) | TR = 2000 ms, TE = 28 ms, matrix size 64 * 64, voxel size 3 * 3 * 3 mm, flip angle = 90°, field of view = 205 * 205 mm | SPM 12; slice-time correction, realignment to the first image, coregistration to the respective structural image of the participant, spatial normalization to the standard EPI template (2*2*2 mm voxels, Montreal Neurological Institute, MNI), and smoothing with an isotropic Gaussian kernel (6 mm full-width at half-maximum). |
| Replication Sample 1 (RS1) | | | | |
| 3 | Siemens 7T | Medical University of Vienna (1309/2018) | TR = 1400 ms, TE = 23 ms, voxel size 1.5 * 1.5 * 1.0 mm, 78 slices, flip angle = 62°, field of view = 192 * 192 * 97.5 mm | SPM12; slice-time correction, realignment, coregistration to the respective structural image of the participant, spatial normalization to the standard EPI template (Montreal Neurological Institute, MNI), and smoothing with an isotropic Gaussian kernel (6 mm full-width at half-maximum). |
| 4 | Siemens 3T Trio | Freie Universität Berlin (NA) | TR = 2000 ms, TE = 30 ms, matrix size 64 * 64, voxel size 3 * 3 * 3 mm, 37 slices, flip angle = 90°, field of view = 192 * 192 mm | SPM12; slice time correction was included during the preprocessing of the fMRI data. In addition, standard preprocessing involved realignment to the mean image of the first run, spatial normalization to the standard EPI template (MNI template), and spatial smoothing with an 8 mm full-width at half-maximum (FWHM) isotropic Gaussian kernel. |
| 5 | Siemens 3T Trio | Freie Universität Berlin (NA) | TR = 2000 ms, TE = 30 ms, matrix size 64 * 64, voxel size 3 * 3 * 3 mm, 37 slices, flip angle = 90°, field of view = 192 * 192 mm | SPM12; slice time correction was included during the preprocessing of the fMRI data. In addition, standard preprocessing involved realignment to the mean image of the first run, spatial normalization to the standard EPI template (MNI template), and spatial smoothing with an 8 mm full-width at half-maximum (FWHM) isotropic Gaussian kernel. |
| 6 | Siemens 3T Trio | Freie Universität Berlin (NA) | TR = 2000 ms, TE = 30 ms, matrix size 64 * 64, voxel size 3 * 3 * 3 mm, 37 slices, flip angle = 90°, field of view = 192 * 192 mm | SPM12; slice time correction was included during the preprocessing of the fMRI data. In addition, standard preprocessing involved realignment to the mean image of the first run, spatial normalization to the standard EPI template (MNI template), and spatial smoothing with an 8 mm full-width at half-maximum (FWHM) isotropic Gaussian kernel. |
| 7 | Siemens 3T Trio | German Psychological Society (NA) | TR = 2000 ms, TE = 30 ms, matrix size 64 * 64, voxel size 3 * 3 * 3 mm, 37 slices, flip angle = 90°, field of view = 192 * 192 mm | SPM8; slice time correction, realignment to the mean image, coregistration to the individual T1-weighted anatomical images as well as spatial normalization to the standard EPI template, reslicing to 3*3*3 mm voxels (Montreal Neurological Institute, MNI template, as implemented in SPM8). Spatial smoothing was performed using an 8mm full-width at half-maximum (FWHM) isotropic Gaussian kernel. |
| 8 | Siemens 3T Trio | German Psychological Society (NA) | TR = 2000 ms, TE = 30 ms, matrix size 64 * 64, voxel size 3 * 3 * 3 mm, 37 slices, flip angle = 90°, field of view = 192 * 192 mm | SPM8; slice time correction, realignment to the mean image, coregistration to the individual T1-weighted anatomical images as well as spatial normalization to the standard EPI template, reslicing to 3*3*3 mm voxels (Montreal Neurological Institute, MNI template, as implemented in SPM8). Spatial smoothing was performed using an 8mm full-width at half-maximum (FWHM) isotropic Gaussian kernel. |
| 9 | Siemens 3T Trio | German Psychological Society (NA) | TR = 2000 ms, TE = 30 ms, matrix size 64 * 64, voxel size 3 * 3 * 3 mm, 37 slices, flip angle = 90°, field of view = 192 * 192 mm | SPM8; slice time correction, realignment to the mean image, coregistration to the individual T1-weighted anatomical images as well as spatial normalization to the standard EPI template, reslicing to 3*3*3 mm voxels (Montreal Neurological Institute, MNI template, as implemented in SPM8). Spatial smoothing was performed using an 8mm full-width at half-maximum (FWHM) isotropic Gaussian kernel. |
| 10 | Siemens 3T Prisma | HSREB of Queen’s University (PSYC-267-22) | TR = 1500 ms, TE = 30 ms, matrix size 84 * 84, voxel size 2.5 * 2.5 * 2.5 mm, flip angle = 65°, field of view = 210 * 210 mm | SPM 12; slice-time correction, realignment to the first image, coregistration to the respective structural image of the participant, spatial normalization to the standard EPI template (2*2*2 mm voxel, Montreal Neurological Institute, MNI), and smoothing with an isotropic Gaussian kernel (6 mm full-width at half-maximum). |
| Replication Sample 2 (RS2) | | | | |
| 11 | Siemens 3T Trio | Cambridgeshire 2 Research Ethics Committee of University of Cambridge (reference: 10/H0308/50). | TR = 2000 ms, TE = 30 ms, matrix size 64 * 64, voxel size 3 * 3 * 3.75 mm, flip angle = 78°, field of view = 192 * 192 mm | fMRIPrep (version 25.2.0); slice-time correction, realignment to the first image, coregistration to the respective structural image of the participant, spatial normalization to the MNI152NLin2009cAsym template, and smoothing with an isotropic Gaussian kernel (6 mm full-width at half-maximum) implemented in SPM 12. |

#### **Table S2**. Study-specific emotional state ratings and regulation success scores.

| Study | Rating Scale | Ratings in “Look” | Ratings in “Regulate” | | Regulation Success |
| --- | --- | --- | --- | --- | --- |
| Discovery Sample (DS) | | | | | |
| 1 | 1 to 5 | 2.51 ± 0.71  [1.15, 4.53] | | 3.22 ± 0.64  [1.15, 4.73] | 0.70 ± 0.68  [-0.73, 2.58] |
| 2 | 1 to 5 | 2.36 ± 0.65  [1.20, 4.57] | | 2.86 ± 0.70  [1.0, 4.80] | 0.51 ± 0.62  [-1.87, 2.25] |
| Replication Sample 1 (RS1) | | | | | |
| 3 | -200 to 200 | -72.09 ± 24.77  [-119.08, -15.46] | | -22.58 ± 32.49  [-82.63, 34.83] | 49.51 ± 34.65  [-0.04, 148.79] |
| 4 | -200 to 200 | -67.59 ± 39.97  [-134.44, 15.69] | | -20.05 ± 36.06  [-95.28, 38.19] | 47.54 ± 40.01  [-16.11, 155] |
| 5 | -200 to 200 | -18.74 ± 59.80  [-183.00, 108.21] | | -1.38 ± 56.33  [-161.79, 106.79] | 17.36 ± 25.02  [-19, 105.36] |
| 6 | -5 to 5 | -1.71 ± 0.86  [-3.29, 0.02] | | -0.84 ± 0.65  [-2.4, 0.5] | 0.86 ± 0.65  [-0.27, 2.1] |
| 7 | 1 to 4 | 2.14 ± 0.54  [1.21, 3.40] | | 2.79 ± 0.54  [1.12, 3.46] | 0.65 ± 0.17  [0.43, 0.93] |
| 8 | 1 to 4 | 2.22 ± 0.72  [1.01, 3.51] | | 2.94 ± 0.71  [1.39, 3.98] | 0.72 ± 0.21  [0.14, 0.98] |
| 9 | -5 to 5 | -1.12 ± 0.91  [-3.43, 1.83] | | -0.82 ± 0.97  [-3.3, 1.43] | 0.30 ± 0.18  [-0.11, 0.66] |
| 10 | -5 to 5 | -1.62 ± 0.94  [-3.7, 1.9] | | 0.35 ± 1.21  [-2.18, 2.63] | 1.97 ± 1.55  [-0.85, 5.7] |
| Replication Sample 2 (RS2) | | | | | |
| 11 | 1 to 10 | 3.00 ± 1.24  [1.00, 9.80] | | 3.59 ± 1.19  [1.20, 8.70] | 0.59 ± 0.76  [-1.2, 2.8] |

*Note*: Higher positive values on the rating scale indicating more positive emotional states. Ratings and regulatory success scores reported as unstandardized mean ± standard deviations; the range of observed values [min, max] is reported in brackets.

#### **Table S3.** Intercorrelations of real-world emotional state measures.

| Emotional experiences in daily life | Anxiety | Stress | Loneliness | Thought  valence |
| --- | --- | --- | --- | --- |
| Anxiety | - | - | - | - |
| Stress | 0.86*** | - | - | - |
| Loneliness | 0.70*** | 0.59*** | - | - |
| Thought valence | -0.41** | -0.43** | -0.23 | - |

*Note*: *** indicates *p* < 0.001; ** indicates *p* < 0.01; based on data from study 10’s experience sampling measures of the RS group.

#### **Table S4.** Sample-specific linear mixed models examining condition differences on absolute pattern expression scores.

| **Predictor** | **Estimate *(SE)*** | ***t*** | ***p*** | ***95% CI*** |
| --- | --- | --- | --- | --- |
| *Full Sample (DS, RS1, RS2)* | | | | |
| Condition (Regulate) | 0.21 (0.04) | 4.75 | < 0.001 | [0.12, 0.31] |
| Age | -0.02 (0.004) | -3.84 | < 0.001 | [-0.03, -0.01] |
| Sex | -0.08 (0.08) | -1.03 | 0.30 | [-0.25, 0.08] |
| *Discovery Sample (DS)* | | | | |
| Condition (Regulate) | 0.40 (0.03) | 11.75 | < 0.001 | [0.29, 0.51] |
| Age | -0.002 (0.01) | -0.33 | 0.74 | [-0.02, 0.01] |
| Sex | -0.01 (0.12) | -0.12 | 0.90 | [-0.26, 0.23] |
| *Replication Sample 1 (RS1)* | | | | |
| Condition (Regulate) | 0.16 (0.03) | 4.70 | < 0.001 | [0.08, 0.24] |
| Age | -0.02 (0.01) | -2.04 | 0.04 | [-0.04, -0.001] |
| Sex | -0.07 (0.13) | -0.52 | 0.60 | [-0.32, 0.19] |
| *Replication Sample 2 (RS2)* | | | | |
| Condition (Regulate) | 0.12 (0.14) | 0.91 | 0.36 | [-0.15, 0.40] |
| Age | -0.02 (0.01) | -3.23 | 0.001 | [-0.03, -0.01] |
| Sex | -0.24 (0.21) | -1.14 | 0.26 | [-0.66, 0.18] |
| *Combined Independent Sample (RS1 & RS2)* | | | | |
| Condition (Regulate) | 0.15 (0.04) | 3.60 | < 0.001 | [0.07, 0.23] |
| Age | -0.02 (0.004) | -4.32 | < 0.001 | [-0.03, -0.01] |
| Sex | -0.13 (0.11) | -1.15 | 0.25 | [-0.34, 0.09] |

*Note:* Reference condition for the main effect of task condition is emotion generation (Look).

#### **Table S5.** Study-specific linear mixed models examining condition differences on absolute pattern expression scores.

| ***Predictor*** | ***Estimate (SE)*** | ***t*** | ***p*** | ***95% CI*** |
| --- | --- | --- | --- | --- |
| ***Discovery Sample – Study 1*** | | | | |
| Condition (Regulate) | 0.37 (0.04) | 10.34 | < 0.001 | [0.30, 0.43] |
| Age | 0.009 (0.01) | 0.73 | 0.47 | [-0.01, 0.03] |
| Sex | -0.03 (0.17) | -0.17 | 0.86 | [-0.36, 0.30] |
| ***Discovery Sample – Study 2*** | | | | |
| Condition (Regulate) | 0.43 (0.04) | 11.91 | < 0.001 | [0.36, 0.51] |
| Age | -0.02 (0.01) | -1.52 | 0.13 | [-0.05, 0.006] |
| Sex | -0.003 (0.17) | -0.02 | 0.99 | [-0.35, 0.34] |
| ***Replication Sample 1 – Study 3*** | | | | |
| Condition (Regulate) | 0.20 (0.06) | 3.32 | 0.002 | [0.08, 0.33] |
| Age | 0.007 (0.08) | 0.08 | 0.93 | [-0.16, 0.18] |
| Sex | -0.001 (0.72) | -0.001 | 1.00 | [-1.49, 1.49] |
| ***Replication Sample 1 – Study 4*** | | | | |
| Condition (Regulate) | 0.13 (0.05) | 2.58 | 0.01 | [0.03, 0.23] |
| Age | -0.15 (0.05) | -2.97 | 0.01 | [-0.25, -0.05] |
| Sex | 0.68 (0.34) | 1.98 | 0.06 | [-0.02, 1.38] |
| ***Replication Sample 1 – Study 5*** | | | | |
| Condition (Regulate) | 0.05 (0.05) | 0.86 | 0.40 | [-0.06, 0.15] |
| Age | -0.06 (0.03) | -1.92 | 0.06 | [-0.13, 0.004] |
| Sex | -0.01 (0.29) | -0.04 | 0.97 | [-0.61, 0.59] |
| ***Replication Sample 1 – Study 6*** | | | | |
| Condition (Regulate) | 0.004 (0.06) | 0.07 | 0.95 | [-0.13, 0.13] |
| Age | -0.02 (0.04) | -0.46 | 0.65 | [-0.09, 0.06] |
| Sex | 0.02 (0.30) | 0.05 | 0.96 | [-0.60, 0.63] |
| ***Replication Sample 1 – Study 7*** | | | | |
| Condition (Regulate) | 0.18 (0.09) | 2.05 | 0.05 | [0.002, 0.36] |
| Age | -0.005 (0.03) | -0.17 | 0.86 | [-0.07, 0.06] |
| Sex | -0.20 (0.38) | -0.54 | 0.60 | [-0.99, 0.58] |
| ***Replication Sample 1 – Study 8*** | | | | |
| Condition (Regulate) | 0.19 (0.12) | 1.53 | 0.14 | [-0.07, 0.44] |
| Age | 0.04 (0.06) | 0.67 | 0.51 | [-0.08, 0.15] |
| Sex | -0.67 (0.41) | -1.62 | 0.12 | [-1.52, 0.19] |
| ***Replication Sample 1 – Study 9*** | | | | |
| Condition (Regulate) | 0.15 (0.08) | 1.98 | 0.05 | [0.002, 0.30] |
| Age | -0.02 (0.01) | -1.64 | 0.11 | [-0.04, 0.004] |
| Sex | -0.17 (0.28) | -0.60 | 0.55 | [-0.74, 0.40] |
| ***Replication Sample 1 – Study 10*** | | | | |
| Condition (Regulate) | 0.31 (0.07) | 4.27 | < 0.001 | [0.17, 0.46] |
| Age | -0.005 (0.03) | -0.18 | 0.86 | [-0.06, 0.05] |
| Sex | -0.11 (0.30) | -0.35 | 0.73 | [-0.71, 0.50] |
| ***Replication Sample 2 – Study 11*** | | | | |
| Condition (Regulate) | 0.12 (0.14) | 0.91 | 0.36 | [-0.15, 0.40] |
| Age | -0.02 (0.006) | -3.23 | 0.001 | [-0.03, -0.008] |
| Sex | -0.24 (0.21) | -1.14 | 0.26 | [-0.66, 0.18] |

#### **Table S6.** Study-specific ROC analyses.

| **Study** | **AUC** | **p** |
| --- | --- | --- |
| ***Discovery Sample (DS)*** |  |  |
| Study 1 | 0.80 | < 0.001 |
| Study 2 | 0.82 | < 0.001 |
| ***Replication Sample 1 (RS1)*** |  |  |
| Study 3 | 0.67 | < 0.001 |
| Study 4 | 0.73 | < 0.001 |
| Study 5 | 0.56 | 0.60 |
| Study 6 | 0.49 | 1 |
| Study 7 | 0.70 | < 0.001 |
| Study 8 | 0.48 | 1 |
| Study 9 | 0.64 | 0.03 |
| Study 10 | 0.72 | < 0.001 |
| ***Replication Sample 2 (RS2)*** |  |  |
| Study 11 | 0.56 | 0.48 |

*Note:* ROC = receiver operating characteristic, AUC = area under the curve.

#### **Table S7.** Relative pattern expression of emotion regulation signature was associated with various aspects of real-world emotional experiences.

| **Predictor** | **Estimate *(SE)*** | ***t*** | ***p*** | ***95% CI*** |
| --- | --- | --- | --- | --- |
| *Dependent variable: Anxiety* | | | | |
| rPES | -0.30 (0.12) | -2.51 | 0.01 | [-0.54, -0.06] |
| Age | 0.01 (0.01) | 1.14 | 0.26 | [-0.01, 0.04] |
| Sex | 0.01 (0.13) | 0.04 | 0.96 | [-0.25, 0.27] |
| *Dependent variable: Stress* | | | | |
| rPES | -0.33 (0.13) | -2.67 | 0.01 | [-0.58, -0.1] |
| Age | 0.02 (0.01) | 1.58 | 0.12 | [-0.01, 0.04] |
| Sex | -0.02 (0.14) | -0.11 | 0.91 | [-0.29, 0.26] |
| *Dependent variable: Loneliness* | | | | |
| rPES | -0.31 (0.12) | -2.63 | 0.01 | [-0.55, -0.1] |
| Age | 0.01 (0.01) | 0.89 | 0.38 | [-0.01, 0.04] |
| Sex | -0.05 (0.13) | -0.38 | 0.71 | [-0.31, 0.21] |
| *Dependent variable: Thought Valence* | | | | |
| rPES | 0.20 (0.08) | 2.57 | 0.01 | [0.04, 0.36] |
| Age | -0.01 (0.01) | -1.22 | 0.23 | [-0.02, 0.01] |
| Sex | 0.12 (0.08) | 1.42 | 0.16 | [-0.04, 0.29] |

*Note:* rPES, relative pattern expression. Emotional experiences in daily life were assessed using self-reports collected through momentary experience sampling on participants’ phones over a one-week period in n = 55 participants from study 10 of the RS1 sample (Wang et al., 2025).

#### **Table S8.** Absolute pattern expression of emotion regulation signature is associated with regulation success across samples.

| **Predictor** | **Estimate (SE)** | **95% CI** | ***t*** | ***p*** |
| --- | --- | --- | --- | --- |
| *Full Sample (DS, RS1, RS2)* |  |  |  |  |
| aPES _Regulate_ | 0.29 (0.06) | [0.18, 0.40] | 5.10 | < 0.001 |
| aPES _Look_ | -0.23 (0.06) | [-0.35, -0.12] | -3.96 | < 0.001 |
| Emotional Reactivity | 0.06 (0.05) | [-0.04, 0.17] | 1.19 | 0.24 |
| Age | -0.002 (0.004) | [-0.01, 0.006] | -0.48 | 0.63 |
| Sex | -0.13 (0.07) | [-0.27, 0.01] | -1.78 | 0.08 |
| *Discovery Sample (DS)* |  |  |  |  |
| aPES _Regulate_ | 0.37 (0.12) | [0.13, 0.60] | 3.11 | 0.002 |
| aPES _Look_ | -0.32 (0.12) | [-0.55, -0.09] | -2.69 | 0.007 |
| Emotional Reactivity | 0.01 (0.09) | [-0.17, 0.20] | 0.15 | 0.88 |
| Age | 0.004 (0.01) | [-0.01, 0.02] | 0.53 | 0.59 |
| Sex | -0.04 (0.10) | [-0.25, 0.16] | -0.42 | 0.67 |
| *Replication Sample 1 (RS1)* |  |  |  |  |
| aPES _Regulate_ | 0.63 (0.13) | [0.38, 0.89] | 4.83 | < 0.001 |
| aPES _Look_ | -0.54 (0.13) | [-0.80, -0.28] | -4.12 | < 0.001 |
| Emotional Reactivity | 0.11 (0.08) | [-0.05, 0.28] | 1.32 | 0.19 |
| Age | -0.001 (0.01) | [-0.02, 0.01] | -0.16 | 0.87 |
| Sex | -0.28 (0.12) | [-0.52, -0.05] | -2.34 | 0.02 |
| *Replication Sample 2 (RS2)* |  |  |  |  |
| aPES _Regulate_ | 0.20 (0.09) | [0.02, 0.39] | 2.22 | 0.03 |
| aPES _Look_ | -0.21 (0.09) | [-0.30, -0.08] | -2.31 | 0.03 |
| Emotional Reactivity | 0.32 (0.19) | [-0.06, 0.70] | 1.68 | 0.10 |
| Age | -0.003 (0.01) | [-0.02, 0.01] | -0.38 | 0.70 |
| Sex | -0.05 (0.20) | [-0.44, 0.34] | -0.26 | 0.80 |
| Cognitive Functioning | 0.11 (0.08) | [-0.05, 0.27] | 1.37 | 0.17 |

*Note*: aPES, absolute pattern expression of emotion regulation signature.

#### **Table S9.** Absolute pattern expression of emotion regulation signature is associated with various aspects of real-world emotional experiences.

| **Predictor** | **Estimate (SE)** | ***t*** | ***p*** | **95% CI** |
| --- | --- | --- | --- | --- |
| *Dependent variable: Emotional Experience Composite* | | | | |
| aPES _Regulate_ | -0.31 (0.11) | -2.74 | 0.009 | [-0.54, -0.08] |
| aPES _Look_ | 0.32 (0.11) | 2.90 | 0.006 | [0.10, 0.54] |
| Age | 0.02 (0.01) | 1.36 | 0.18 | [-0.008, 0.04] |
| Sex | 0.02 (0.12) | 0.16 | 0.88 | [-0.22, 0.26] |
| *Dependent variable: Anxiety* | | | | |
| aPES _Regulate_ | -0.30 (0.13) | -2.34 | 0.02 | [-0.55, -0.04] |
| aPES _Look_ | 0.30 (0.12) | 2.46 | 0.02 | [0.06, 0.55] |
| Age | 0.01 (0.01) | 1.13 | 0.26 | [-0.01, 0.04] |
| Sex | 0.01 (0.13) | 0.05 | 0.96 | [-0.26, 0.27] |
| *Dependent variable: Stress* | | | | |
| aPES _Regulate_ | -0.35 (0.13) | -2.62 | 0.01 | [-0.61, -0.08] |
| aPES _Look_ | 0.33 (0.13) | 2.55 | 0.01 | [0.07, 0.58] |
| Age | 0.02 (0.01) | 1.56 | 0.13 | [-0.01, 0.05] |
| Sex | -0.02 (0.14) | -0.13 | 0.90 | [-0.30, 0.26] |
| *Dependent variable: Loneliness* | | | | |
| aPES _Regulate_ | -0.29 (0.12) | -2.29 | 0.03 | [-0.54, -0.04] |
| aPES _Look_ | 0.32 (0.12) | 2.69 | 0.01 | [0.08, 0.57] |
| Age | 0.01 (0.01) | 0.90 | 0.37 | [-0.01, 0.04] |
| Sex | -0.04 (0.13) | -0.34 | 0.73 | [-0.31, 0.22] |
| *Dependent variable: Thought Valence* | | | | |
| aPES _Regulate_ | 0.20 (0.08) | 2.40 | 0.02 | [0.03, 0.36] |
| aPES _Look_ | -0.20 (0.08) | -2.52 | 0.02 | [-0.36, -0.04] |
| Age | -0.01 (0.01) | -1.21 | 0.23 | [-0.03, 0.01] |
| Sex | 0.12 (0.09) | 1.40 | 0.17 | [-0.05, 0.29] |

*Note:* aPES, absolute pattern expression. Emotional experiences in daily life were assessed using self-reports collected through momentary experience sampling on participants’ phones over a one-week period in n = 55 participants from the RS1 sample (Wang et al., 2025).

**Table S10.** Age does not interact with rPES in predicting regulation success in the Replication Sample 2 (RS2).

| **Predictor** | **Estimate *(SE)*** | ***t*** | ***p*** | ***95% CI*** |
| --- | --- | --- | --- | --- |
| rPES | 0.16 (0.07) | 2.10 | 0.04 | [0.01, 0.31] |
| Emotional Reactivity | 0.06 (0.13) | 0.47 | 0.64 | [-0.20, 0.32] |
| Age | -0.004 (0.01) | -0.70 | 0.49 | [-0.02, 0.01] |
| Sex | -0.07 (0.19) | -0.34 | 0.73 | [-0.46, 0.33] |
| Cognitive Functioning | 0.10 (0.08) | 1.32 | 0.19 | [-0.05, 0.26] |
| rPES * Age | 0.001 (0.003) | 0.31 | 0.76 | [-0.01, 0.01] |

*Note*: rPES, relative pattern expression of emotion regulation signature.

**Table S11.** Influence of methodological choices on associations between neural signature expression and regulation success.

| **Predictor** | **Estimate (*SE*)** | ***95 % CI*** | ***t*** | ***p*** |
| --- | --- | --- | --- | --- |
| *Relative pattern expression of unnormalized activation maps* | | | | |
| rPES | 0.15 (0.03) | [0.09, 0.21] | 5.16 | < 0.001 |
| Emotional Reactivity | 0.01 (0.01) | [-0.02, 0.04] | 0.68 | 0.49 |
| Age | 0.001 (0.003) | [-0.004, 0.006] | 0.24 | 0.81 |
| Sex | -0.15 (0.07) | [-0.28, -0.01] | -1.72 | 0.07 |
| *Absolute pattern expression of Regulate-Look contrast image* | | | | |
| aPES | 0.12 (0.02) | [0.08, 0.16] | 5.58 | < 0.001 |
| Emotional Reactivity | 0.01 (0.01) | [-0.02, 0.04] | 0.86 | 0.39 |
| Age | -0.001 (0.003) | [-0.01, 0.004] | -0.46 | 0.64 |
| Sex | -0.14 (0.07) | [-0.28, 0.004] | -1.79 | 0.06 |
| *Relative pattern expression using a separate signature of picture-induced negative affect* | | | | |
| rPES | -0.03 (0.02) | [-0.07, 0.02] | -1.21 | 0.23 |
| Emotional Reactivity | 0.09 (0.05) | [-0.002, 0.18] | 1.79 | 0.06 |
| Age | -0.01 (0.003) | [-0.01, 0.001] | -1.81 | 0.06 |
| Sex | -0.16 (0.08) | [-0.32, 0.004] | -1.85 | 0.06 |
| *Relative pattern expression using a separate signature of reappraisal success* | | | | |
| rPES | 0.001 (0.03) | [-0.05, 0.06] | 0.05 | 0.96 |
| Emotional Reactivity | 0.06 (0.05) | [-0.003, 0.15] | 1.39 | 0.16 |
| Age | -0.001 (0.003) | [-0.001, 0.006] | -0.29 | 0.77 |
| Sex | -0.17 (0.08) | [-0.32, 0.003] | -1.85 | 0.06 |
